# Macroevolutionary diversification patterns of the polyploid-rich genus *Azorella* (Apiaceae) in New Zealand

**DOI:** 10.64898/2026.12.23.776518

**Authors:** Weixuan Ning, Heidi M. Meudt, William G. Lee, Peter B. Heenan, Jennifer A. Tate

**Affiliations:** School of Agriculture and Environment, Massey University, Palmerston North 4442, New Zealand; Museum of New Zealand Te Papa Tongarewa, Wellington 6011, New Zealand; Bioeconomy Science Institute, Dunedin, New Zealand; Botany Department, University of Otago, Dunedin, New Zealand; New Zealand Institute for Bioeconomy Science, Lincoln 7640, New Zealand; School of Food Technology and Natural Sciences, Massey University, Palmerston North, 4442, New Zealand

**Keywords:** *Azorella* section *Schizeilema* (Apiaceae), Angiosperms353, ecological niche modelling, genome downsizing, Hyb-Seq, macroevolutionary diversification, New Zealand, PacBio long reads, polyploidy, whole-genome duplication

## Abstract

**Background and Aims:** Post-polyploidization evolutionary processes are considered to be key drivers of plant diversification. Polyploid-rich genera containing species of different ploidy levels provide a natural framework for examining how macroevolutionary diversification patterns may change with increasing ploidy.

**Methods:** *Azorella* section *Schizeilema* is endemic to New Zealand, comprising a monophyletic group with14 ecologically diverse polyploid taxa spanning three ploidy levels (4*x*, 6*x*, and 10*x*). Here, by integrating a phylogenomic framework for section *Schizeilema* with comparisons of macroevolutionary traits, including homeologous gene copy number variation, genome size, stomatal guard cell length, and ecological niche differentiation, we investigated how these traits differ across ploidy levels.

**Key Results:** We developed a novel approach that combines Hyb-Seq of Angiosperms353 baits with long-read PacBio sequencing. Our results showed that longer read length can improve the recovery of both targeted loci and homeologous gene copies over short-read sequencing by reducing the intron gaps between exons. Within section *Schizeilema*, variation in homeologous gene copy number and holoploid genome size (2C ranging from 4.32 to 14.6 pg) provided additional evidence of interspecific hybridization and polyploidization. In contrast, stomatal guard cell length was not significantly correlated with 2C genome size. The comparison of niche space for 11 taxa within the same ploidy level showed multiple niche shift patterns within this lineage (e.g., niche conservatism, niche novelty and niche contraction).

**Conclusions:** Overall, we found the diversification of polyploid species may relate to a number of factors, including their differing origins (including their subgenome donors), ages, reticulate histories, niche shifts, and post-polyploidization genomic changes.

## 1. INTRODUCTION

All flowering plants have had at least once ancient whole genome duplication (WGD) event in their evolutionary history (Jiao *et al*. 2011), with many other lineages including young polyploids (neopolyploids) that comprise up to one-third of the diversity of extant vascular plant species (Wood *et al*. 2009). Understanding the diversification patterns of polyploid species remains challenging because of the complex evolutionary changes that occur during post-polyploidization processes (Soltis *et al*. 2009, 2015; Clark and Donoghue 2018; Van de Peer *et al*. 2020; Ning *et al*. 2024), which are thought to be key drivers of speciation (Wendel 2015; Wang *et al*. 2021). Most quantitative genomic and morphological comparisons investigating post-polyploidization changes have been limited to tetraploids and their diploid ancestor species (Stebbins 1971; Sattler *et al*. 2016; Clo and Kolář 2021; Meirmans and Kolář 2025). In contrast, polyploid-rich genera comprising closely-related polyploid species at different ploidy levels provide ideal models to investigate the macroevolutionary changes that might accompany higher ploidy levels (Meudt *et al*. 2021; Ning *et al*. 2024; Twyford *et al*. 2025).

A common phenomenon that occurs during plant post-WGD evolution is genome downsizing (Leitch and Bennett 2004; Greilhuber *et al*. 2005). Here, genome size refers to the total amount of DNA in a nucleus (holoploid; C-value in pg; 2C nucleus). For newly formed polyploids, genome size is expected to be additive of its parental genome sizes, regardless of whether it is an allopolyploid (with different subgenomes, i.e., homeologous copies originating from different species) or an autopolyploid (duplication of the same genome set in one species, i.e., homologous copies) (Otto and Whitton 2000). However, monoploid genome size (1Cx, amount of DNA in one set of chromosomes or a 1*x* genome) tends to decrease after WGD in flowering plants, resulting in genome downsizing (Leitch and Bennett 2004; Meudt *et al*. 2015; Wang *et al*. 2021). Genome downsizing after the formation of neopolyploids is thought to be an important process for their establishment as it can lead to a diploid-like state through diploidization (Wendel 2015; Soltis *et al*. 2015; Li *et al*. 2021; Wang *et al*. 2021).

Genome size can be altered during post-WGD via different genomic changes, including unequal homeologous recombination (Wang *et al*. 2021), large-scale chromosome reorganization, and changes in tandem repeats and transposable elements (Leitch and Bennett 2004; Zuccolo *et al*. 2007; Dodsworth *et al*. 2016; Wendel *et al*. 2018; Wang *et al*. 2021).

Compared to their diploid parental species, neopolyploids can have more genomic heterogeneity and genomic plasticity, which may lead to higher phenotypic plasticity and stress tolerance (Leitch and Leitch 2008; Van de Peer *et al*. 2020). Macromorphological traits, such as plant size, following polyploidization can be difficult to predict, given that these traits are regulated by more complex biological networks from both subgenomes during the post-WGD process (Chen 2007; Knight and Beaulieu 2008; Leitch and Leitch 2008; te Beest *et al*. 2012). Notably, many cellular-level micromorphological traits may be correlated with total 2C genome sizes (i.e., gigas effect) across angiosperms (Francis *et al*. 2008; Beaulieu *et al*. 2008; Peeters and Van de Peer 2026). Similarly, stomatal guard cell length, epidermal cell size, and cell cycle duration have been shown to be positively correlated with genome size, whereas stomatal density may be negatively correlated with genome size (Beaulieu *et al*. 2008).

Ecological and environmental conditions add additional layers of complexity to predicting the consequences of WGD (Qiu *et al*. 2019; Van de Peer *et al*. 2020). Higher genomic plasticity in neopolyploids may also allow sufficient time for them to adapt to the initial selective forces, and following the post-WGD changes, this plasticity may eventually promote new habitat colonization and ecological niche differentiation of polyploids (Stebbins 1971; Wendel *et al*. 2018). Indeed, both auto- and allopolyploid plants generally tend to show broader habitat ranges compared to their diploid ancestors (te Beest *et al*. 2012; Paape *et al*. 2020;

Luque *et al*. 2022). By contrast, ecological niche evolution (i.e., niche shifts or niche conservatism) has no clear trend when comparing polyploids to diploids (Glennon *et al*. 2014; Marchant *et al*. 2016). Quantifying and comparing the niche space of closely related polyploids can help to clarify the role of environmental variables to promote species diversification (Hutchinson 1957; López-Jurado *et al*. 2022; Moraes *et al*. 2022).

Polyploid-rich plant genera that are endemic to islands provide ideal systems for investigating the macroevolutionary patterns of neopolyploids (Soltis *et al*. 2015; Meudt *et al*. 2021). The New Zealand (NZ) polyploid-rich genus *Azorella* comprises two sections, *Schizeilema* and *Stilbocarpa,* with a total of 18 taxa (species, subspecies, and varieties) (Nicolas *et al*. 2025; Ning *et al*. 2026). *Azorella* taxa in both sections have a perennial rhizomatous growth form and can reproduce vegetatively via stolons (Plunkett and Nicolas 2017). Three megaherbs in section *Stilbocarpa*, namely *A. polaris* (6*x*) (Beuzenberg and Hair, 1983), *A. robusta* (ploidy unknown), and *A. lyallii* (ploidy unknown), can have large leaves up to 1 m across compared to the smaller rosette leaves of the 15 taxa in section *Schizeilema,* which have leaves 1 to 3 cm wide. Species in *Azorella* section *Schizeilema* [ploidy levels of 4*x*, 6*x* and 10*x* (*x* = 8); (Hair 1980)] are mostly found on the three main islands of New Zealand (i.e., North Island, South Island, and Stewart Island) compared to the megaherbs of section *Stilbocarpa* which are endemic to the NZ subantarctic islands and Stewart Island. The exceptions are *Azorella fragosea* (ploidy unknown), which is endemic to New South Wales, Australia, and *A. schizeilema* (4*x*), which is endemic to Auckland Islands and Campbell Islands, NZ. The NZ mainland species in section *Schizeilema* vary in their ploidy levels: one decaploid *A. colensoi*, three hexaploids (*A. hookeri*, *A. nitens*, and *A. cockaynei*) and several tetraploids (all remaining species, probably also including *A. pallida,* which was previously reported to be hexaploid; see Results) (Table S1).

In this study, 13 polyploid *Azorella* taxa from sections *Schizeilema* and *Stilbocarpa* were selected to infer the phylogenetic relationships of NZ *Azorella* and understand their post-WGD macroevolutionary patterns. The phylogeny of these 13 polyploid species was reconstructed using a Hyb-Seq approach (Weitemier *et al*. 2014) that can efficiently capture the conserved exons of selected loci (often as single copy nuclear genes) to resolve their evolutionary relationships. Combining Hyb-Seq with the Angiosperms353 bait kit (Johnson *et al*. 2019), which can capture up to 353 single copy nuclear genes in any flowering plant lineage, we developed a novel approach to use PacBio SMRT^®^ sequencing platform (Pacific Biosciences) to improve the recovery efficiency of all gene copies over other short-read platforms. We aim to answer the following questions: 1) Can we improve the recovery efficiency of polyploid homeologous copies (and potential paralogs) of the targeted loci and the resolution and support of the resulting phylogeny using longer PacBio-sequenced Hyb-Seq reads? 2) Are polyploidy-associated traits, including genome size variation (2C), stomatal guard cell length and homeologous copy number variation among target-enriched genes, informative about the species origins or relationships of NZ *Azorella*? And 3) How informative are niche comparison (via environmental niche modelling) and post-WGD genome processes, such as genome downsizing or upsizing, to the macroevolutionary diversification of *Azorella* polyploids?

## 2. MATERIALS AND METHODS

### 2.1 Taxon Sampling & Hyb-Seq Preparation for PacBio Sequencing

We re-sampled field-collected leaves dried on silica gel and herbaria material (CANB and NYBG) that had been sequenced previously Ning et al. (2026) (Table S1). In total, including the outgroups *A. burkartii* and *A. ranunculus* from *Azorella* section *Ranunculus* (Plunkett and Nicolas 2017), 20 individuals representing 15 *Azorella* taxa were sampled for testing this new sequencing approach (Table S2). For most taxa, only one individual was sampled, except for *A. haastii* subsp. *haastii* (three individuals representing their previously identified three paraphyletic groups), and *A. haastii* subsp*. cyanopetala* (two individuals representing two different plastome groups) (Ning *et al*. 2026). In addition, for *A. hookeri* and *A. nitens,* which are distributed on both the North and South Islands, one individual of each species from each island was included.

After extracting DNA from leaf tissue using the DNeasy^®^ Plant Mini Kit (QIAGEN, Hilden, Germany), DNA integrity levels were visualized on 1% agarose gels and concentrations were measured using the Qubit™ dsDNA HS Assay Kit (Thermo Fisher Scientific, Waltham, MA, USA). We constructed genomic libraries using the NEBNext^®^ UltraTM II Library Prep kit (New England Biolabs), slightly modifying the manufacturer’s protocol and using a customized bead-based size selection step (Stortchevoi *et al*. 2020) to select DNA fragments ranging from 1 kbp to 2 kbp long (Supplementary Appendix S1). Each genomic library was barcoded with a pair of NEBNext^®^ Multiplex Oligos for Illumina and its profile was checked on a LabChip^®^ GX Touch™ nucleic acid analyzer (PerkinElmer). Next, all the DNA libraries were pooled with equimolar volumes into one batch prior to hybridization with the Angiosperms353 universal baits (Johnson *et al*. 2019) following the myBaits^®^ Kit Manual V5. The genomic library pool was purified using AMPure PB^®^ beads to remove DNA fragments less than 500 bp, and SMRTbell library construction was accomplished using the SMRTbell Express Template Prep Kit 2.0. The final genomic library pool was sequenced on a PacBio SMRT Cell 8M (Australian Genome Research Facility, Brisbane, Australia).

### 2.2 Recovery Rates of Targeted Genes & Phylogenetic Reconstruction

PacBio circular consensus sequencing reads were demultiplexed into individual sample reads using barcoding information in LIMA v. 2.6.0 (https://lima.how/; PacBio, 2021; Supplementary Appendix S2), and the read length distributions were calculated for each sample. For 18 PacBio sequenced individuals, their Illumina Hyb-Seq data were also available, from the same individual or from the same population (Ning *et al*. 2026). Illumina Hyb-Seq reads for the 18 replicated samples were downloaded from NCBI (PRJNA885464), including one extra sample, *A. lycopodioides,* which had only Illumina Hyb-Seq reads available and was selected as the outgroup for downstream analyses (Table S2). Next, the targeted supercontigs (exons, introns and flanking regions) were extracted using PacBio Hyb-Seq data and Illumina Hyb-Seq data, respectively, using HybPiper v. 2 (Johnson *et al*. 2016) (Supplementary Appendix S3). Furthermore, the topologies of reconstructed ASTRAL v5.7.7 trees (Mirarab *et al*. 2014) and the concordance levels of gene trees were compared for the PacBio dataset and the Illumina dataset (Supplementary Appendix S3). Finally, the two datasets (i.e., Illumina and PacBio reads) were merged to increase sequencing depth and coverage for recovering single copy nuclear genes (Supplementary Appendix S4).

The merged dataset (Appendix S4) was reanalysed using HybPiper to extract the supercontigs of target-enriched genes with adjusted parameter settings for ‘paralog_min_length_percentage’ set to 0.5 (instead of the default, 0.75) to increase the chances of extracting the recovered homeologous sequences. After filtering for genes without stitched exons (Supplementary Appendix S4), the supercontigs and their extracted homeologous sequences were aligned and trimmed using the same methods and thresholds as above (Supplementary Appendix S3). Gene trees of each locus were reconstructed in IQ-TREE2 v. 2.2.0.5 (Minh *et al*. 2020) and summarised into an ASTRAL tree with ASTRAL-PRO 2 (Zhang and Mirarab 2022), with an additional supplied mapping file (-a) to allow alleles (homeologs) to be mapped to the same individual.

Gene copy number variation that represents the number of extracted homeologs per targeted locus were calculated for 189 selected loci and averaged for each of the 21 sequenced individuals (Supplementary Appendix S4). In addition, to determine whether low gene copy number variation was due to an insufficient number of sequenced reads, the supercontig recovery rate of the same set of selected genes was calculated (Supplementary Appendix S4).

### 2.3 Genome Size & Ploidy Level Variation

Genome sizes (2C values) of 28 individuals from 13 New Zealand *Azorella* species (including one *A. lyallii* that had no genetic sequencing data available) were measured using the CyFlow® Space flow cytometer at Manaaki Whenua – Landcare Research (Christchurch, New Zealand), with a modified Otto two-step method (Otto 1990) that substituted DAPI with Propidium Iodine (PI) (Heenan *et al*. 2022). Two cultivated species with different genome sizes were selected as internal standards: *Pisum sativum* L. (pea; 2C = 8.80 pg) and *Vicia faba* L. [(broad bean; 2C = 25.64 pg) (Doležel *et al*. 1992)].

For each sampled individual, 1 cm^2^ fresh leaf tissue (field-collected or greenhouse grown) was co-chopped with one of the selected standards in 1 mL ice-cold Otto buffer I with a stainless-steel razor blade, then incubated for 2 min on ice to release the nuclei. The supernatant was filtered through a 30 μm Celltrics filter (PARTEC GmbH) to remove the cell debris, and the released nuclei were stained with 2.5 ml of Otto buffer II that contained 1 mg/mL PI and incubated for 1 min. Each sample was measured using a CyFlow® Space with a 488 nm laser as the excitation source. Each sample was measured three times, and each measurement was validated by the presence of two clear narrow peaks on a PI density plot, which included 2,000 to 10,000 counted nuclei. The average coefficient of variation values (CV) was calculated for the measured samples and the co-chopped standards, respectively, with a threshold below 5% considered to be acceptable. Additional genome size data from the South American endemic species *A. burkartii* and *A. lycopodioides* from Ptáček et al. (2023) were also included in downstream analyses.

Published chromosome numbers for 14 of the sampled *Azorella* taxa are listed in Table S1 (note that the chromosome numbers of *A. burkartii* and *A. fragosea* are unknown). For New Zealand *Azorella* taxa, we confirmed the identification of the CHR herbarium chromosome vouchers of Hair (1980), and estimated the ploidy level of the samples by comparing the genome size measured here with their published chromosome numbers (see Results).

### 2.4 Genome Size Evolution

Phylogenetic signal (Pagel’s λ based on Pagel 1999) between the reconstructed ASTRAL-PRO tree and the measured genome sizes was calculated using ‘phylosig’ in the R package phytools (Revell 2012). Pagel’s λ can range between 0 < λ < 1 representing different degrees of phylogenetic signal. When λ = 0 (no phylogenetic signal) the tested variable evolves independently from the phylogeny, whereas when λ = 1, a pure Brownian motion model is indicated (Felsenstein 1973)] and the tested variable is highly dependent upon the phylogenetic relationships.

Ancestral monoploid genome size was estimated using maximum likelihood for a continuous trait using the ‘ace.ml’ function in the R package phytools with the Brownian motion evolution model. Tree tips that did not have genome size or ploidy level data were pruned from the ASTRAL-PRO tree prior to analyzing and plotting the estimated ancestral genome size values using the ggtree package in R (Yu *et al*. 2017).

### 2.5 Stomatal Guard Cell Length

The lower leaf epidermis from 50 field-collected samples stored on silica-gel and from nine herbarium specimens were photographed using scanning electron microscopy (SEM) representing 18 *Azorella* taxa (including two taxa, *A. schizeilema* and *A. lyallii,* for which no sequencing data were available). The stomatal guard cell length was chosen for analysis because this is a character that shows sensitivity to genome size changes (Beaulieu *et al*. 2008), and especially to WGD events (Masterson 1994; Lattier *et al*. 2019). The measurements were taken on each image using the software ImageJ v.1.52 (Schindelin *et al*. 2012). Prior to pooling all measurements together of samples stored at different conditions, the guard cell length of five individuals from five *Azorella* taxa for which samples were available from both silica-gel material and herbarium specimens were compared to determine whether measurement results varied between the different sampling types (see Results).

One to three fully expanded leaves from different individuals of each population were selected and photographed. For each individual, and depending on the leaf size, images were taken at 200x magnification of one to four different flat areas on the leaf with evenly distributed stomata. Only *A. lycopodioides,* which has curled leaves, was photographed at 1000x.

Multiple (20 to 30) guard cells were measured in each image, and these were averaged for each population and each taxon to allow comparison among individuals and taxa.

### 2.6 Extracting Georeferenced Records and Bioclimate Data

Georeferenced records of 16 *Azorella* taxa (Table S1) were extracted and downloaded from GBIF (https://www.gbif.org/) in September 2022 using the R package ‘rgbif’ (Chamberlain *et al*. 2022) in RStudio (R Core Team 2014). For New Zealand endemic *Azorella* taxa, additional herbarium specimen records from WELT and CHR herbarium databases and research-grade observations from iNaturalist ( https://inaturalist.nz/) were downloaded. After removing duplicated records, the remaining records were filtered through the R package CoordinateCleaner (Zizka *et al*. 2019) to remove any that mapped to erroneous locations (e.g., in the ocean or an urban location). For New Zealand *Azorella* taxa, records were filtered for each taxon by their known distributional range (Plunkett and Nicolas 2017) (Table S1) and collection year (removing those collected prior to 1800).

Bioclimate data in 30 arc seconds resolution (approx. 1 km^2^) of 19 environmental layers and elevation (in meters) were downloaded from WorldClim 2 (Fick and Hijmans 2017) for three regions: South America (Chile and Argentina), Australia (New South Wales), and New Zealand (including the New Zealand subantarctic islands), respectively. The elevation and 19 bioclimate data for the records of all 16 *Azorella* taxa were extracted from the downloaded environmental layers using the R package ‘raster’ (Hijmans 2012; Fick and Hijmans 2017). We removed any georeferenced occurrence records that did not have any extracted climate data prior to averaging the remaining values for each taxon for downstream analysis.

### 2.7 Environmental (Ecological) Niche Modelling

Environmental niche models (ENM) can predict a species’ potential geographic distribution based on the abiotic and biotic conditions from its known georeferenced occurrence data (Kearney and Porter 2009; reviewed in Bates and Bertelsmeier 2021). We performed ENM on the 11 taxa in *Azorella* section *Schizeilema* endemic to mainland New Zealand (North, South and Steward Island). The Australian species, *A. fragosea,* and the more distantly related species in section *Stilbocarpa* (from the New Zealand subantarctic islands) and section *Ranunculus* (from South America) (Ning *et al*. 2026), were not included because their chromosome numbers and ploidy levels are unknown (see Results). In addition, bioclimate data are not well resolved for the subantarctic island archipelagoes (e.g., Snares, Auckland, and Campbell Islands).

To perform ENM, first the correlation matrix of environmental layers (19 bioclimate layers plus elevation) was calculated using the ‘raster.cor.matrix’ function in the R package ENMtools (Warren *et al*. 2021), and correlated layers with a cutoff threshold of 0.75 were identified and removed using ‘findCorrelation’ as implemented in the R caret (Kuhn 2008). Ecological niches were modelled using the MaxEnt model (i.e., maximum entropy modelling) in ENMtools using seven selected environmental layers (see Results). We set 70% of the georeferenced records as training data to construct the model and the remaining 30% were used as test data to assess the performance of the predicted model for each taxon. The area under the curve (AUC) of the receiver operating characteristic was calculated to measure the accuracy of the predicted species distribution results (Peterson *et al*. 2008). AUC ranges from 0.5, where the model is no better than random, to 1, where the model can efficiently predict the species distribution. The R function ‘enmtools.vip’ in ENMtools was used to calculate the importance of the seven variables as environmental predictors in niche modelling for each taxon.

Niche breadth (B2 values based on Levins 1968) was calculated to represent the breadth of suitable climate conditions of a taxon, which can range from 0 (highly specialized species) to 1 (generalist species with higher environmental tolerances) (Sexton *et al*. 2017). Niche overlap (Schoener’s D based on Schoener 1968) was calculated to evaluate the similarity of a pair of modelled niches and can range from 0 (no similarity) to 1 (identical projection). We calculated the niche breadth of predicted species distribution range using ‘raster.breadth’ for each taxon and performed pairwise niche overlap analysis using ‘raster.overlap’ in ENMTools, respectively.

### 2.8 Correlations Between Measured Traits

To investigate the macroevolutionary divergence of polyploidy-associated traits, NZ *Azorella* ploidy levels were compared to 2C genome sizes and the number of homeologous copies, to determine: 1) the total genome size changes after WGD; and 2) if higher polyploids have more homeologous copies per targeted gene due to polyploidization (using the formula: Homeologous copy number = Ploidy level + Supercontig recovery rate; see Appendix S4). In addition, the correlation between 2C genome and stomatal guard cell length was calculated to explore: 3) the cell upscaling effect that has been shown to occur in plants with larger genome sizes (Beaulieu *et al*. 2008).

Furthermore, NZ *Azorella* ploidy levels were also compared to post-WGD associated traits (e.g., 1Cx genome sizes, 19 bioclimate plus elevation layers extracted environmental data, and niche breadth) of taxa in section *Schizeilema* to reveal: 1) post-polyploidization genomic modification processes, such as genome downsizing (Leitch and Bennett 2004); 2) environmental divergence, which may be correlated with polyploidization; and 3) niche evolution patterns between different ploidy levels (Parisod and Broennimann 2016).

We used least-squares linear regression (LM) that excluded phylogenetic signal, and phylogenetic generalized least-squares (PGLS) regression (Orme *et al*. 2013) that included phylogenetic signal (estimated λ = “ML”) to perform the correlation tests in the R package CAPER. The phylogeny of the clade comprising section *Schizeilema* was selected from the ASTRAL-PRO tree for the PGLS modelling. The adjusted *R* square values (*R*^2^) and *P* values were calculated for each model.

## 3. RESULTS

### 3.1 Comparison of PacBio and Illumina Platforms for Hyb-Seq Sequencing

In total, we generated 3,327,814 PacBio HiFi reads with quality scores of Q20 or greater for 20 *Azorella* individuals. Of these, 3,178,842 (95.52%) reads were successfully demultiplexed for each sampled individual using their Illumina dual-barcoded sequences. On average, 70% of an individual’s sequenced reads were 500 bp to 1.5 kbp long (Table S3). Given the library profile differences, the South American individual *A. ranunculus* (Azranunculus_NYBG2447_pacbio) that had limited leaf material and low DNA input resulted in the fewest sequenced reads (10,930) compared to individual *A. hookeri* (Azhookeri_Cas_pacbio) which had the most reads (360,801).

When the same settings were used to extract supercontigs and homeologs in HybPiper2 for sequences from the two different platforms, the 18 individuals had a similar number of genes with exons assembled (average: 273) in both Illumina Hyb-Seq and PacBio Hyb-Seq datasets (Table S4). However, compared to the Illumina dataset, the PacBio dataset had on average 3.5 times the number of genes with homeolog by length warning (35 vs. 10) and twice the number of genes without stitched exons (205 vs. 101). In spite of these differences, ASTRAL trees reconstructed from 304 and 284 gene trees using IQ-TREE2 for Illumina and PacBio datasets, respectively, exhibited similar topologies and gene concordance levels (Fig. S1).

When analysing the supercontigs from both datasets together (i.e., combining the extracted supercontigs from two datasets in one), the reconstructed ASTRAL tree based on 281 filtered gene trees showed high concordance levels between the same individuals that were sequenced by the two different platforms (Fig. S2), except for the hexaploid, *A. hookeri*, and the sister species, *A. nitens* and *A. cockaynei*. Given the similar and highly congruent phylogenetic results based on the PacBio and Illumina datasets in separate and combined analyses (Fig. S2; Table S4), we merged the Illumina and PacBio reads for each of the 18 individuals to improve the extraction of supercontigs and homeologs (see details in Supplementary Appendix S4).

### 3.2 Phylogenetic Analysis

All 21 individuals, including the two samples *A. hookeri* (Azhookeri_Mon_pacbio) and *A. nitens* (Aznitens_Boy_pacbio) that had only PacBio sequence reads, one outgroup individual from South America *A. lycopodioides* (Azlycopodioides_NYBG2433_illumina) that had only Illumina sequence reads and the remaining 18 individuals that had sequence reads from both platforms, were reanalysed in HybPiper2 with modified homeologs detection parameters to extract supercontigs and homeologs. The results (Table S5) show that each individual had on average 308 genes with exons assembled, which included 209 genes without stitched exons, 90 genes with homeologs detected by length (i.e., multiple homeologs had a length longer than 50% of reference gene sequences), and 115 genes with homeologs detected by depth (i.e., multiple homeologs were detected regardless their *de novo* assembled length compared to the reference gene). The final dataset comprised 227 targeted genes (see Supplementary Appendix S4), which included both extracted supercontigs and homeologs.

Each trimmed gene alignment was on average 679 bp in length and had on average 52 informative sites. The multi-labelled gene trees reconstructed in IQ-TREE2 were summarized into a species tree using ASTRAL-PRO. The backbone of this tree was supported by high local posterior probabilities and showed that section *Stilbocarpa* (Sub) was sister to the clades of section *Schizeilema* (NZ1, NZ2 and Au) and section *Ranunculus* (SA) (Fig. 1). Within section *Schizeilema*, the NZ1 group contained species in three ploidy levels: the sister tetraploid species, *A. roughii* and *A. allanii,* which are closely related to the Australian *A. fragosea*, plus a grade of the sister hexaploid species, *A. nitens* and *A. cockaynei,* which is sister to the hexaploid *A. hookeri* and the decaploid *A. colensoi*. The NZ2 group contained mostly tetraploid species, including *A. hydrocotyloides*, *A. exigua*, *A. pallida* and the two non-monophyletic subspecies, *A. haastii* subsp. *haastii* and *A. haastii* subsp. *cyanopetala*.

**Fig. 1.**
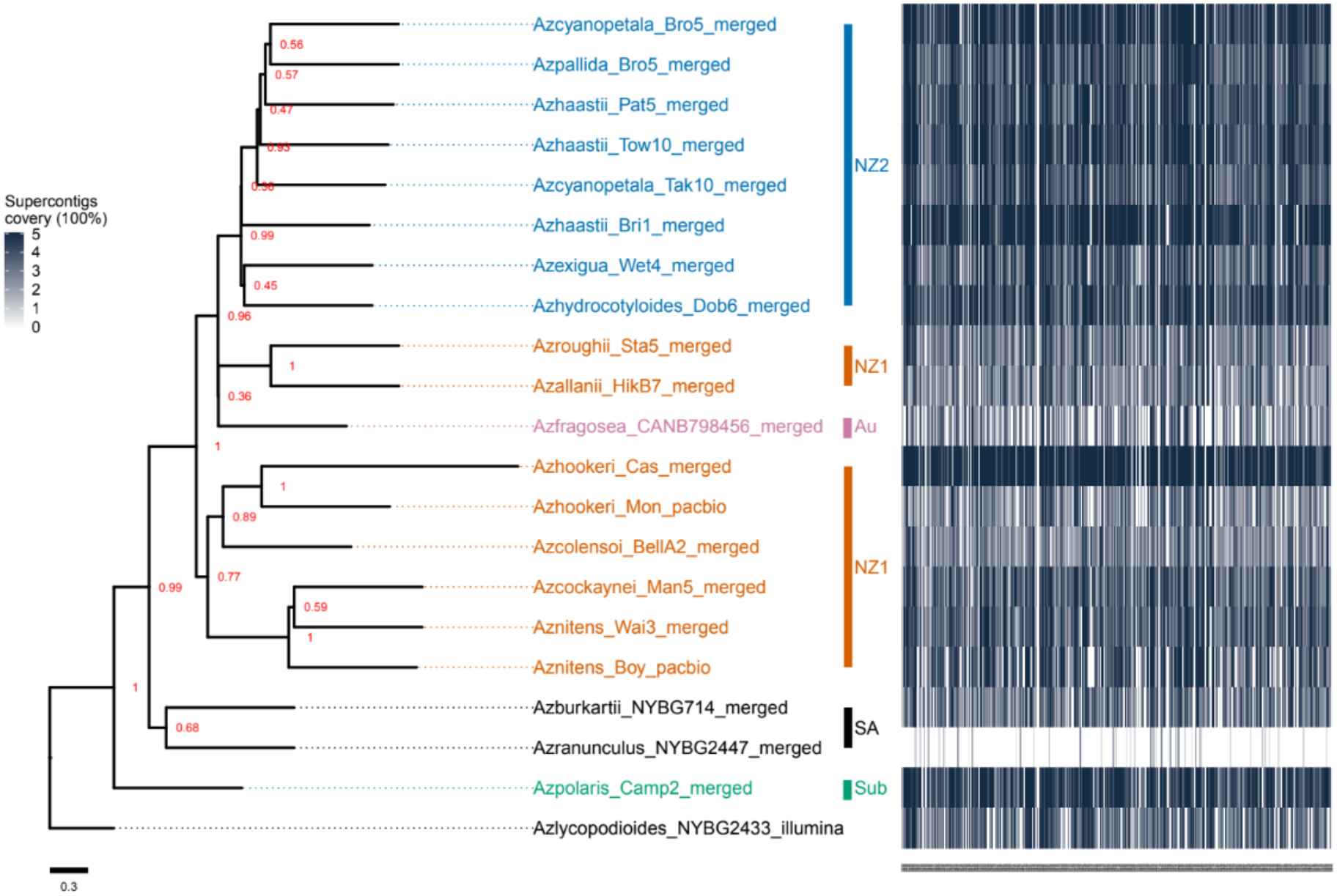
Reconstructed phylogenetic ASTRAL-PRO tree for 21 individuals representing 13 New Zealand and Australian *Azorella* taxa, as well as three South American taxa (for information about sample names, see Table S2). Each node is labelled with its local posterior probability. The assigned genetic groups: New Zealand (NZ1, NZ2), Australia (Au), South America (SA) and subantarctic islands (Sub), are labelled at the tips of the tree. The heatmap shows the average supercontig recovery rates for each sample, which ranged from 0 to 500% [100 % = complete recovery of exons for the length of the HybPiper selected reference. The rates higher than 100%, and up to 500% = supercontigs (including all reference exons, targeted gene introns or flanking regions) were recovered].

Regarding species relationships within section *Schizeilema*, the ASTRAL-PRO tree exhibited mostly low local posterior probability values for many species and in some cases short branch lengths (e.g., *A. fragosea,* the sister species of *A. roughii* and *A. allanii*, and the species in NZ2).

### 3.3 Analysis of Genome Size and Ploidy Level

The genome size of 28 individuals from 14 New Zealand *Azorella* taxa were measured using flow cytometry. The measured 2C DNA content showed that ploidy does not vary within species for which multiple individuals were measured (Table S6). Therefore, the average 2C values of each taxon were calculated to represent total genome size (Table 1; Fig. 2).

**Fig. 2.**
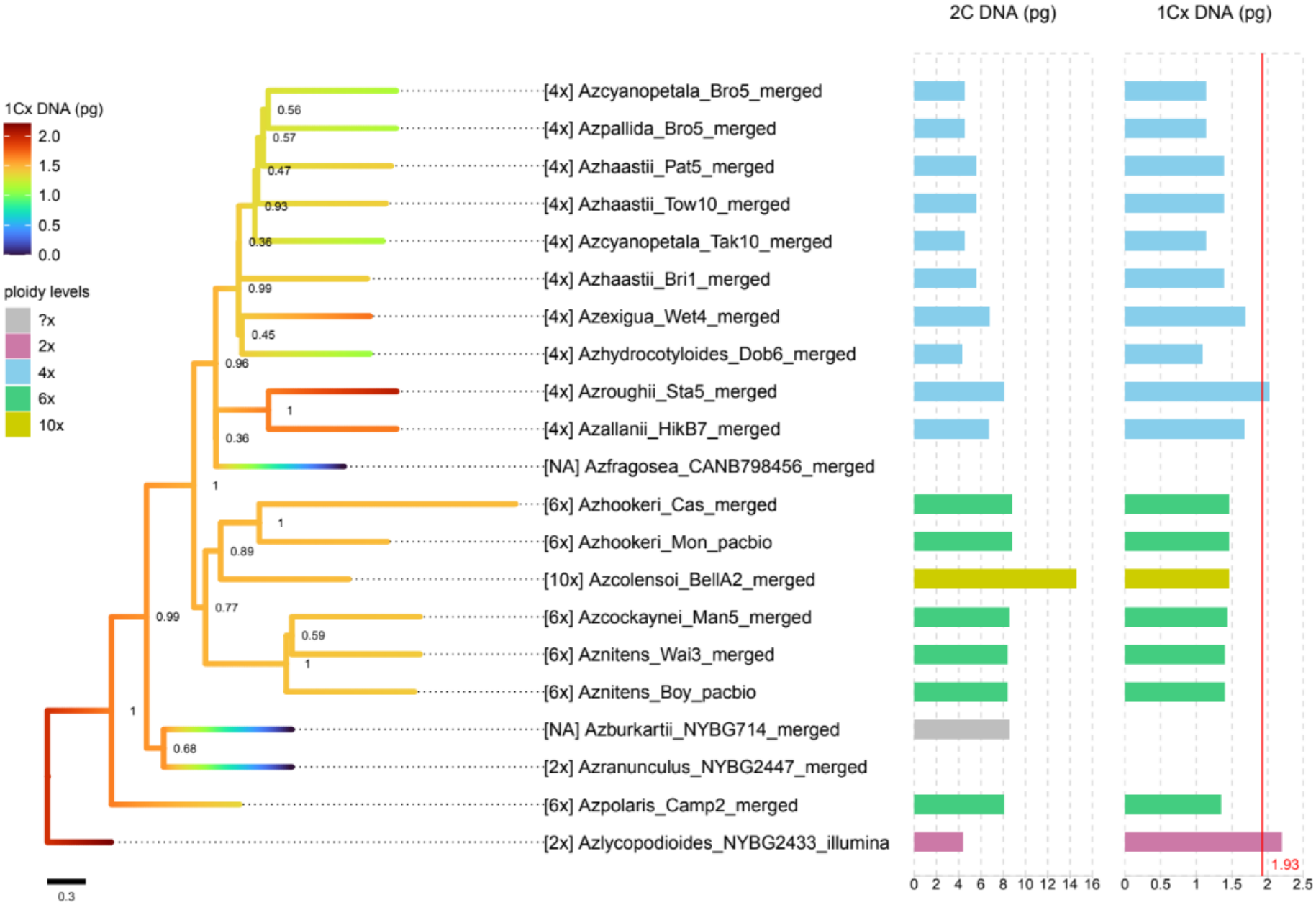
Estimated ancestral monoploid genome sizes (1Cx) in *Azorella* section *Schizeilema* mapped onto the ASTRAL-PRO phylogenetic tree (see Fig. 1). Branches are coloured by the estimated ancestral 1Cx values (scale bar on the left shows 1Cx range from 1 to 2.25 pg). Genome size values (2C and 1Cx) are plotted to the right of the tree, and the estimated ancestral genome size (1Cx) 1.93 pg is represented by the red line.

**Table 1.**
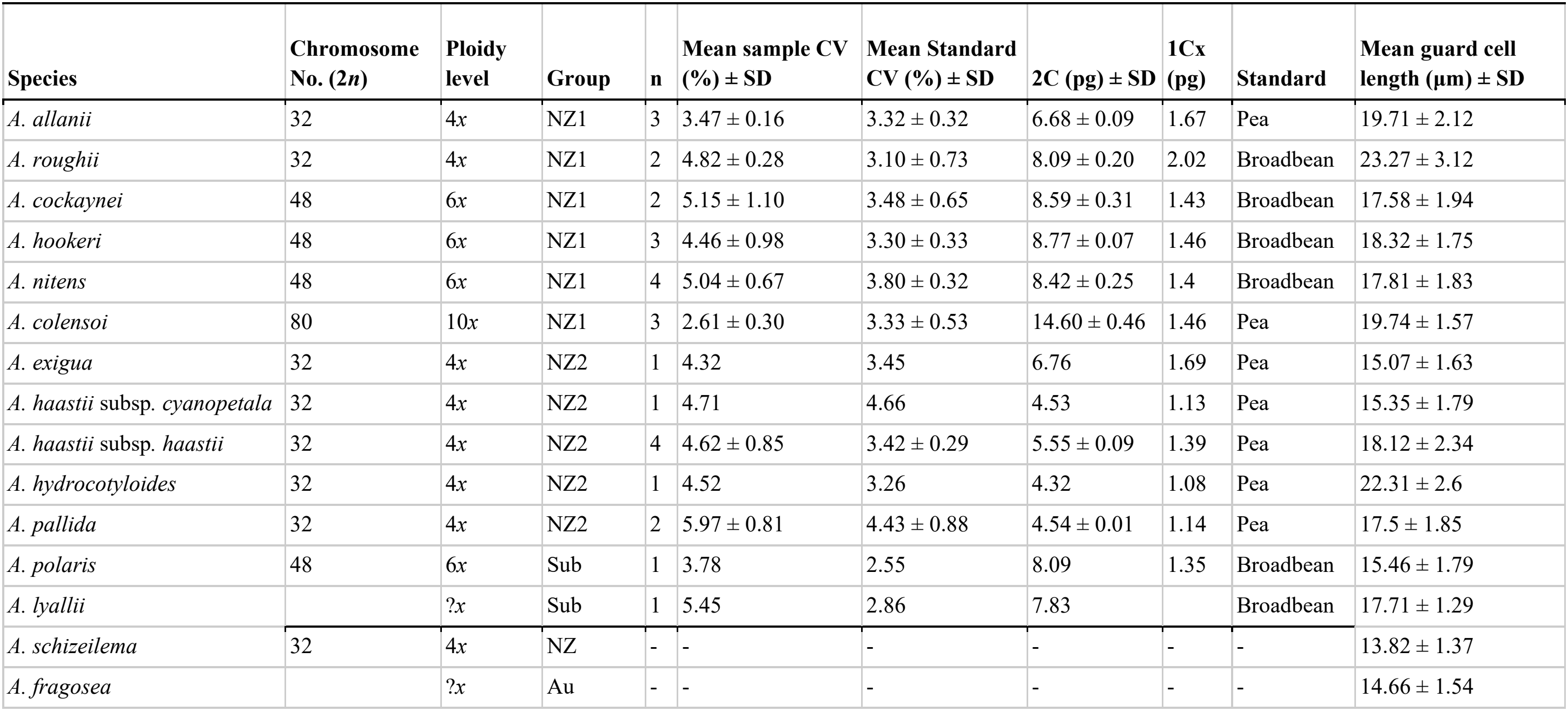
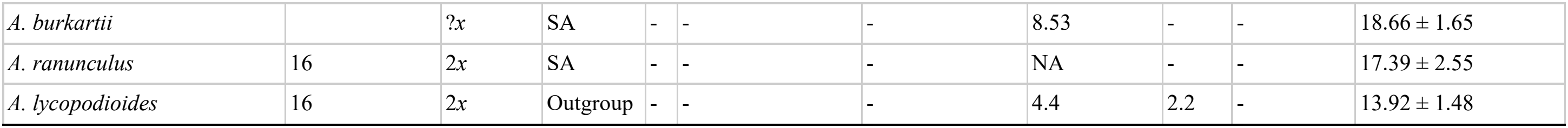
Genome size (2C) estimation of New Zealand *Azorella* polyploid species using flow cytometry with two standards, pea (2C = 8.08 pg) and broadbean (2C = 25.64 pg) (see Methods). Groups represent phylogenetic clades and/or geographical distributions (see Fig. 1). Chromosome numbers (2*n*) were from Hair (1980) for New Zealand *Azorella* (NZ1 and NZ2), by Beuzenberg and Hair (1983) for subantarctic island megaherbs (Sub), or by Moore (1967) for South American outgroups (SA). n refers to the number of individuals included in the genome size study for each species or subspecies. Mean values of CV and SD were calculated for tested samples and selected standards. Genome sizes for the South American species were estimated by Ptáček et al. (2023). The monoploid 1Cx genome size was calculated by dividing the holoploid 2C genome size by ploidy level. Mean guard cell length was measured and calculated in the current study as stated in the Methods. New Zealand *Azorella* taxa (with 2C measured; above the line) are ordered by the chromosome number within each genetic group.

| **Species** | **Chromosome No. (2*n*)** | **Ploidy level** | **Group** | **n** | **Mean sample CV (%) ± SD** | **Mean Standard CV (%) ± SD** | **2C (pg) ± SD** | **1Cx (pg)** | **Standard** | **Mean guard cell length (µm) ± SD** |
|---|---|---|---|---|---|---|---|---|---|---|
| *A. allanii* | 32 | 4*x* | NZ1 | 3 | 3.47 ± 0.16 | 3.32 ± 0.32 | 6.68 ± 0.09 | 1.67 | Pea | 19.71 ± 2.12 |
| *A. roughii* | 32 | 4*x* | NZ1 | 2 | 4.82 ± 0.28 | 3.10 ± 0.73 | 8.09 ± 0.20 | 2.02 | Broadbean | 23.27 ± 3.12 |
| *A. cockaynei* | 48 | 6*x* | NZ1 | 2 | 5.15 ± 1.10 | 3.48 ± 0.65 | 8.59 ± 0.31 | 1.43 | Broadbean | 17.58 ± 1.94 |
| *A. hookeri* | 48 | 6*x* | NZ1 | 3 | 4.46 ± 0.98 | 3.30 ± 0.33 | 8.77 ± 0.07 | 1.46 | Broadbean | 18.32 ± 1.75 |
| *A. nitens* | 48 | 6*x* | NZ1 | 4 | 5.04 ± 0.67 | 3.80 ± 0.32 | 8.42 ± 0.25 | 1.4 | Broadbean | 17.81 ± 1.83 |
| *A. colensoi* | 80 | 10*x* | NZ1 | 3 | 2.61 ± 0.30 | 3.33 ± 0.53 | 14.60 ± 0.46 | 1.46 | Pea | 19.74 ± 1.57 |
| *A. exigua* | 32 | 4*x* | NZ2 | 1 | 4.32 | 3.45 | 6.76 | 1.69 | Pea | 15.07 ± 1.63 |
| *A. haastii* subsp. *cyanopetala* | 32 | 4*x* | NZ2 | 1 | 4.71 | 4.66 | 4.53 | 1.13 | Pea | 15.35 ± 1.79 |
| *A. haastii* subsp. *haastii* | 32 | 4*x* | NZ2 | 4 | 4.62 ± 0.85 | 3.42 ± 0.29 | 5.55 ± 0.09 | 1.39 | Pea | 18.12 ± 2.34 |
| *A. hydrocotyloides* | 32 | 4*x* | NZ2 | 1 | 4.52 | 3.26 | 4.32 | 1.08 | Pea | 22.31 ± 2.6 |
| *A. pallida* | 32 | 4*x* | NZ2 | 2 | 5.97 ± 0.81 | 4.43 ± 0.88 | 4.54 ± 0.01 | 1.14 | Pea | 17.5 ± 1.85 |
| *A. polaris* | 48 | 6*x* | Sub | 1 | 3.78 | 2.55 | 8.09 | 1.35 | Broadbean | 15.46 ± 1.79 |
| *A. lyallii* |  | ?*x* | Sub | 1 | 5.45 | 2.86 | 7.83 |  | Broadbean | 17.71 ± 1.29 |
| *A. schizeilema* | 32 | 4*x* | NZ | - | - | - | - | - | - | 13.82 ± 1.37 |
| *A. fragosea* |  | ?*x* | Au | - | - | - | - | - | - | 14.66 ± 1.54 |
| *A. burkartii* |  | ?*x* | SA | - | - | - | 8.53 | - | - | 18.66 ± 1.65 |
| *A. ranunculus* | 16 | 2*x* | SA | - | - | - | NA | - | - | 17.39 ± 2.55 |
| *A. lycopodioides* | 16 | 2*x* | Outgroup | - | - | - | 4.4 | 2.2 | - | 13.92 ± 1.48 |

The 2C genome size *of Azorella* section *Schizeilema* showed a 3.4-fold difference from the smallest (4.32 pg in *A. hydrocotyloides;* 2*n* = 4*x* = 32) to the largest (14.6 pg in *A. colensoi;* 2*n* = 10*x* = 80). The tetraploids showed the largest genome size variation, from 4.32 pg (*A. hydrocotyloides*) to 8.09 pg (*A. roughii*). Although *A. pallida* was previously reported as a hexaploid (2*n* = 6*x* =48) (Hair 1980), the genome size measured here is 4.54 pg, which is more similar to that of the tetraploids. By contrast, the three mainland New Zealand hexaploids, *A. hookeri*, *A. nitens* and *A. cockaynei,* had a similar average genome size of 8.59 pg. Similarly, the subantarctic island megaherbs *A. lyallii* (?*x*) and *A. polaris* (6*x*) had measured genome sizes of 7.83 pg and 8.09 pg, respectively. The average genome size of the sole New Zealand decaploid, *A. colensoi,* was 14.60 pg. Genome size (2C) of sampled *Azorella* showed strong phylogenetic signal (λ = 1).

The identifications of the New Zealand *Azorella* voucher specimens (CHR) for the previously published chromosome numbers by Hair (1980) were confirmed, except for *A. pallida,* whose specimen listed in the publication could not be located. Given the close relationships and similar genome sizes of *A. pallida* and the other tetraploid species in NZ2, we consider the sampled individual of *A. pallida* (2C 4.54pg) to be tetraploid (2*n* = 4*x* = 32) for downstream analyses.

Monoploid genome size (1Cx) in New Zealand *Azorella* ranged from 1.08 pg to 2.02 pg (Table 1). Three hexaploids (*A. nitens*, *A. cockaynei* and *A. hookeri*) had similar 1Cx values (c. 1.42 pg) and seven tetraploids exhibited variation of 1Cx genome sizes to different degrees (ranging from 1.08 pg to 2.02 pg). By contrast, the decaploid *A. colensoi* also had a 1Cx similar to hexaploid *A. hookeri* (1.46 pg). The estimated monoploid ancestral genome size of all three *Azorella* sections (*Schilzeilema*, *Stilbocarpa*, and *Ranunculus*) was 1.93 pg (95% confidence interval 1.75 – 2.11) (Fig. 2). Only *A. roughii* (2.02 pg) had a monoploid genome size that was higher than the estimated ancestral 1Cx genome size, whereas all remaining taxa showed various levels of genome downsizing.

### 3.4 Analysis of Guard Cell Length

Among the five individuals assessed using both drying methods, the difference in stomatal guard cell length was not significantly different (Student’s *t*-test, *P* = 0.7645), with observed lengths 0.28–0.91 µm (1–5%) greater in herbarium specimens than in silica gel–dried leaf samples (Table S7). Of the 18 *Azorella* taxa measured (Table S8), including two additional taxa (i.e., *A. schizeilema* and *A. lyallii,* for which no sequence data were available), the tetraploids showed the largest variation in average measured guard cell length, ranging from 13.82 μm in *A. schizeilema* to 23.38 μm in *A. roughii* (Table 1). *Azorella haastii* subsp. *Haastii* exhibited the largest intraspecific guard cell length variation (Fig. S3).

Among South American taxa, *A. lycopodioides* (2*x*) showed the smallest length (13.92 μm), whereas *A. ranunculus* (2*x*) and *A. burkartii* (?*x*) had lengths of 17.39 μm and 18.67 μm, respectively. The three mainland New Zealand hexaploids (*A. nitens*, *A. hookeri* and *A. cockaynei*) showed similar average results c. 17.91 μm. The subantarctic island endemic *A. polaris* (6*x*) and *A. lyallii* (?*x*) averaged 15.47 and 17.71 μm, respectively. By contrast, *A. colensoi* (10*x*) averaged 19.74 μm.

### 3.5 Copy Number Variation of Homeologs

The average copy number of homeologs for the 189 selected loci varied from 0.24 in *A. ranunculus* (Azranunculus_NYBG2447_merged) to 2.06 in *A. hookeri* (Azhookeri_Cas_merged) (Table 2). Overall, New Zealand hexaploids (*A. nitens*, *A. hookeri*. *A. cockaynei* and *A. polaris*) had high numbers of homeologs that were above 1.75, except for Azhookeri_Mon_pacbio with 1.53, which may be due to its lower supercontig recovery rate (3.13). The sole decaploid sample of *A. colensoi* (Azcolensoi_BellA2_merged) had the second lowest supercontig recovery rate (2.85) and a mean of 1.68 homeologous copies per locus. All tetraploids had homeolog copies per targeted locus ranging from 1.26 in *A. allanii* (Azallanii_HikB7_merged) to 1.69 in *A. haastii* subsp. *cyanopetala* (Azcyanopetala_Bro5_merged). By contrast, excluding *A. ranunculus* (Azranunculus_NYBG2447_merged), which had few homeologs due to insufficient sequence reads (Table 2), the average number of homeolog copies for South American and Australian taxa approached 1.

**Table 2.** The average extracted gene copy number and mean supercontig recovery rate (a ratio of 1.0 corresponds to 100% of the reference exon length) for 189 selected target-enriched loci for each sequenced individual of New Zealand *Azorella* included in the PacBio and Illumina sequencing (Supplementary Appendix S4). The individual ID represents the sampled individual (e.g., Azhookeri_Cas population of *Azorella hookeri*) and sequenced reads sourced (e.g., Illumina, PacBio or the merged reads from both sequencing platforms). For ploidy level, see Table 1. Individuals are listed in descending order of mean gene copy number.

| **Individual ID** | **Ploidy level** | **Mean gene copy number** | **Mean supercontig recovery rates** |
|---|---|---|---|
| Azhookeri_Cas_merged | 6*x* | 2.06 | 6.19 |
| Aznitens_Boy_pacbio | 6*x* | 1.79 | 4.33 |
| Aznitens_Wai3_merged | 6*x* | 1.79 | 4.09 |
| Azpolaris_Camp2_merged | 6*x* | 1.77 | 5.01 |
| Azcockaynei_Man5_merged | 6*x* | 1.76 | 3.99 |
| Azcyanopetala_Bro5_merged | 4*x* | 1.69 | 5.4 |
| Azcolensoi_BellA2_merged | 10*x* | 1.68 | 2.85 |
| Azhaastii_Bri1_merged | 4*x* | 1.58 | 5.73 |
| Azpallida_Bro5_merged | 4*x* | 1.57 | 4.25 |
| Azhaastii_Tow10_merged | 4*x* | 1.55 | 5.06 |
| Azhydrocotyloides_Dob6_merged | 4*x* | 1.54 | 4.65 |
| Azhookeri_Mon_pacbio | 6*x* | 1.53 | 3.13 |
| Azhaastii_Pat5_merged | 4*x* | 1.52 | 4.62 |
| Azcyanopetala_Tak10_merged | 4*x* | 1.51 | 4.24 |
| Azexigua_Wet4_merged | 4*x* | 1.45 | 4.09 |
| Azroughii_Sta5_merged | 4*x* | 1.42 | 3.34 |
| Azallanii_HikB7_merged | 4*x* | 1.26 | 3.13 |
| Azfragosea_CANB798456_merged | ?*x* | 1.14 | 3.36 |
| Azburkartii_NYBG714_merged | ?*x* | 1.08 | 3.49 |
| Azlycopodioides_NYBG2433_illumina | 2*x* | 0.97 | 3 |
| Azranunculus_NYBG2447_merged | 2*x* | 0.24 | 0.3 |

### 3.6 Environmental Niche Modelling

Environmental niche modelling of 11 New Zealand mainland *Azorella* taxa (Fig. 2) was performed using 1,120 filtered georeferenced records and 7 selected environmental layers (i.e., BIO2, BIO3, BIO5, BIO8, BIO9, BIO13 and BIO15) (Fig. S4). The predicted geographic distribution range for the 11 *Azorella* taxa covered most of their known species’ distribution (Fig. 3). All the taxa had at least 20 presence records for niche modelling, except for *A. allanii* and *A. cockaynei* which had only 13 and 16, respectively (Table 3). In addition, AUC values for all training models as calculated by ENM tools (Table 3) showed that two widely distributed hexaploids, *A. nitens* and *A. hookeri* were classified as good models (0.8 to 0.9), whereas all remaining taxa were excellent (0.9 to 1).

**Fig. 3.**
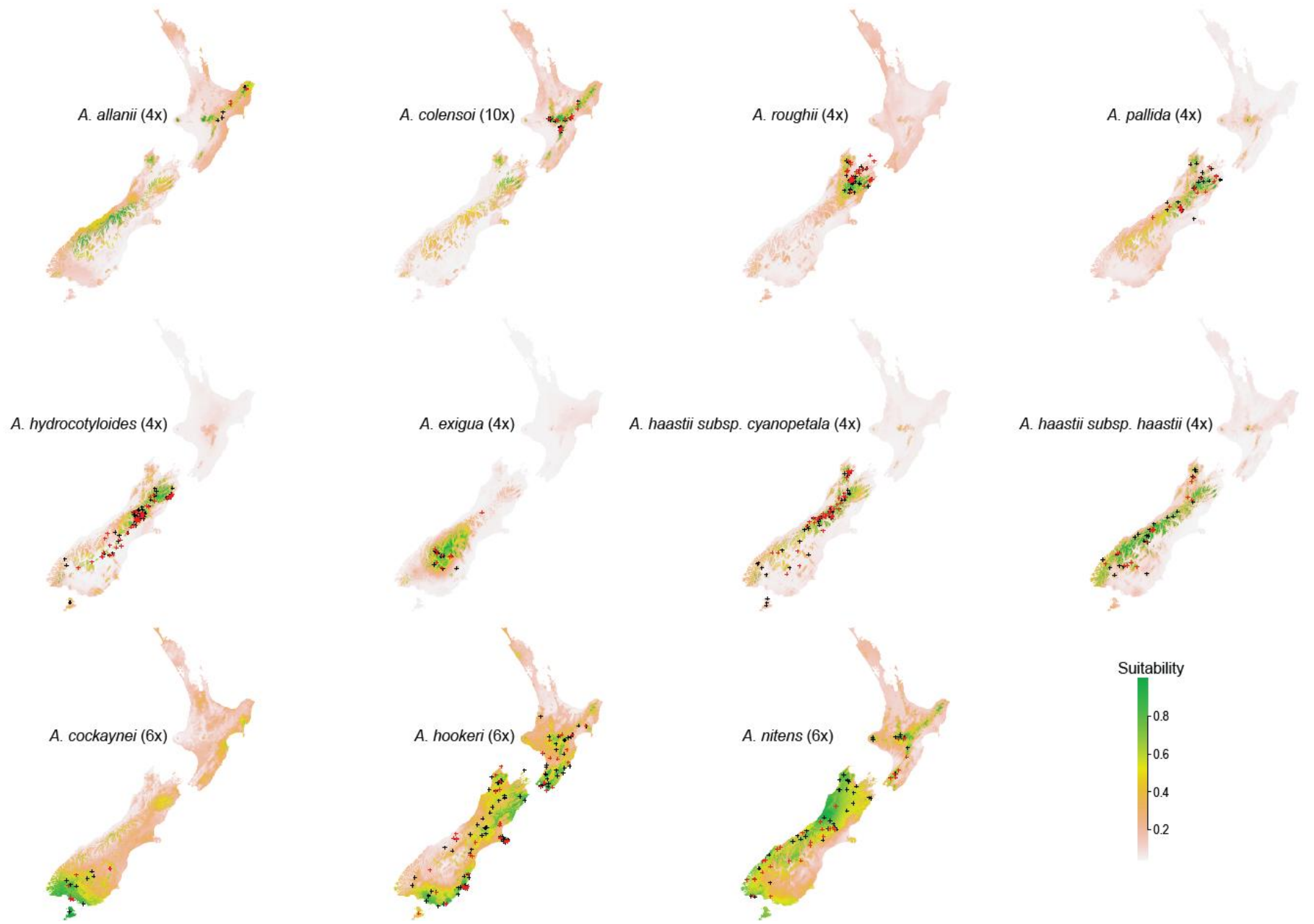
Ecological niche modelling outcomes for 11 New Zealand mainland endemic *Azorella* taxa. Species names are labelled above each predicted suitability plot starting with North Island endemic species in the upper left to South Island endemic species in the lower right. The training individuals used to build each niche model in MaxEnt are labelled with a black cross, whereas the testing individuals are labelled with a red cross. The scale bar shows the suitability score, which ranges from 0 (not suitable) to 1 (highly suitable).

**Table 3.** ENMtools niche modelling results for each mainland New Zealand endemic *Azorella* species and subspecies in section *Schizeilema*. The number of individuals for building the model (training samples) and for testing the model (testing samples) are given, as well as the AUC values used to evaluate niche model performance. Niche breadth was estimated using the predicted suitability range of each taxon. Species are listed in descending order of niche breadth within each ploidy level.

| **Species** | **Ploidy level** | **Group** | **no. training sample** | **no. testing sample** | **Training evaluation AUC** | **Niche breadth** |
|---|---|---|---|---|---|---|
| *A. exigua* | 4*x* | NZ2 | 25 | 12 | 0.97 | 0.2 |
| *A. hydrocotyloides* | 4*x* | NZ2 | 168 | 73 | 0.98 | 0.21 |
| *A. haastii* subsp. *cyanopetala* | 4*x* | NZ2 | 104 | 45 | 0.95 | 0.25 |
| *A. haastii* subsp. *haastii* | 4*x* | NZ2 | 54 | 24 | 0.94 | 0.25 |
| *A. pallida* | 4*x* | NZ2 | 49 | 22 | 0.95 | 0.27 |
| *A. roughii* | 4*x* | NZ1 | 98 | 42 | 0.98 | 0.34 |
| *A. allanii* | 4*x* | NZ1 | 13 | 6 | 0.94 | 0.46 |
| *A. cockaynei* | 6*x* | NZ1 | 16 | 8 | 0.93 | 0.62 |
| *A. hookeri* | 6*x* | NZ1 | 136 | 59 | 0.84 | 0.7 |
| *A. nitens* | 6*x* | NZ1 | 81 | 35 | 0.82 | 0.72 |
| *A. colensoi* | 10*x* | NZ1 | 35 | 15 | 0.97 | 0.29 |

The environmental predictor importance analysis (Table S9) showed BIO8 (Mean Temperature of Wettest Quarter) was important for the North Island endemic species *A. allanii* and *A. colensoi*, whereas BIO5 (Max Temperature of Warmest Month) was important for all remaining South Island endemic taxa (including those occurring on both the North and South Islands, *A. hookeri* and *A. nitens*), except for *A. exigua* (BIO2 = Mean Diurnal Range) and *A. pallida* (no particular high importance values for any predictor).

The three hexaploids had high niche breadth values (Table 3): *A. nitens* (0.72), *A. hookeri* (0.70) and *A. cockaynei* (0.62). Two NZ1 tetraploids had medium values, *A. allanii* (0.46) and *A. roughii* (0.34). The decaploid *A. colensoi* (0.29) had the lowest niche breadth among NZ1 taxa. All NZ2 tetraploids showed niche breadth values between 0.20 to 0.27. The mean niche overlap value (Schoener’s *D*) across all species pairs was 0.52. We considered niche overlap scores (Schoener’s *D*) above 0.65 to be highly overlapped niche pairs (Fig. 4). Niche overlap analysis (Fig. 4) showed the following taxon pairs in NZ1 had high similarity values: *A. allanii* and *A. colensoi*, *A. allanii* and *A. nitens*, and *A. nitens* and *A. hookeri*. Whereas within NZ2, similar niche taxon pairs were mostly between four taxa including: *A. haastii* subsp*. cyanopetala*, *A. haastii* subsp*. haastii*, *A. hydrocotyloides* and *A. pallida*. By contrast, *A. exigua* showed the lowest niche overlap compared to all species pairs (average across all species pairs Schoener’s *D =* 0.39).

**Fig. 4.**
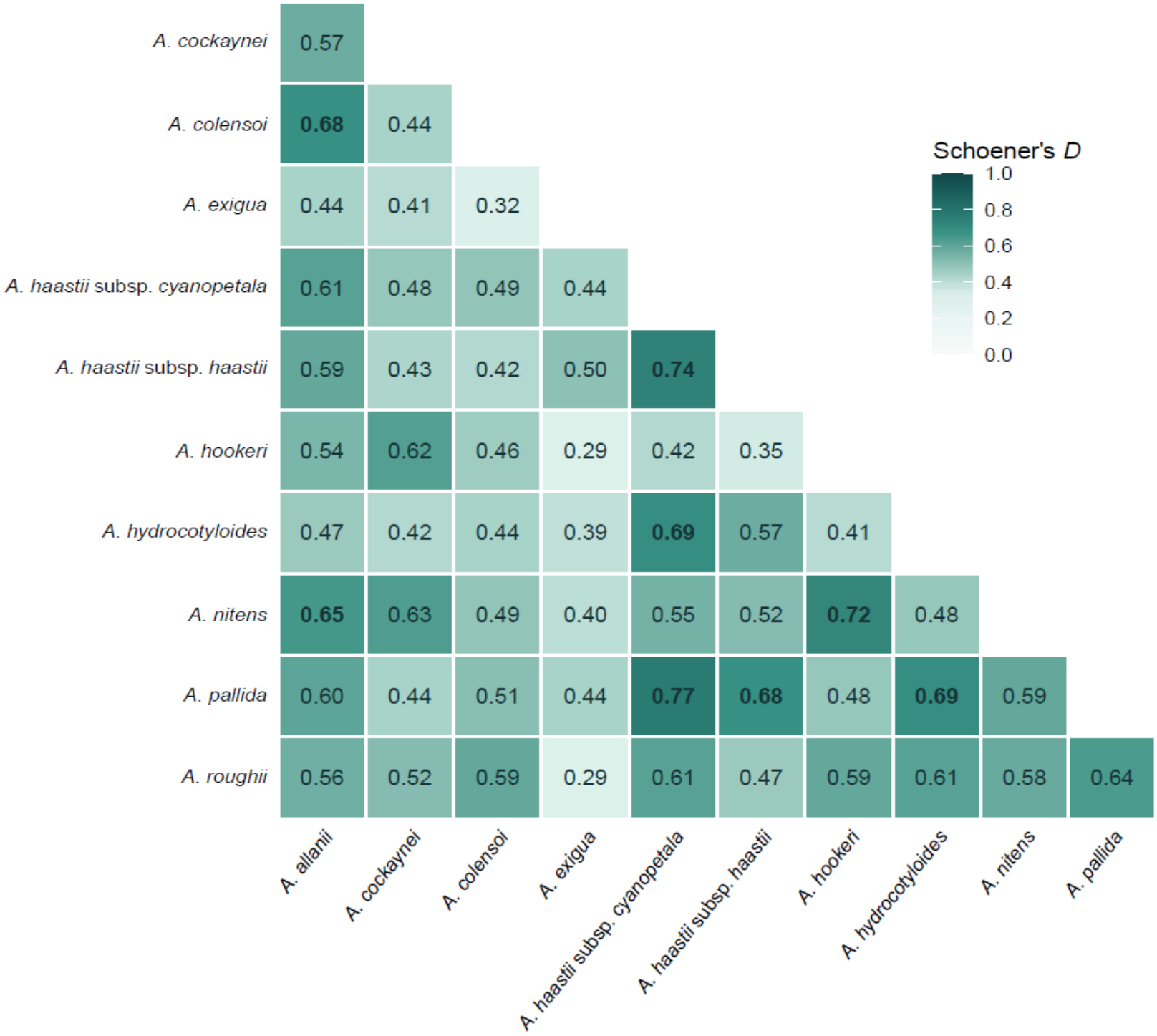
Pairwise niche overlap comparison using Schoener’s *D* scores for species and subspecies of New Zealand *Azorella* section *Schizeilema*. The colour gradients indicate overlap (Schoener’s *D*), which ranges from 0 to 1, and the values (Schoener’s *D*) 0.65 or higher are shown in bold text (see main text).

### 3.7 Correlation between WGD Associated Traits

For taxa in section *Schizeilema*, the correlation analyses between polyploidy-associated traits showed: 1) higher ploidy levels were significantly positively correlated with 2C genome size (*P* < 0.001; Fig. 5a); 2) 2C genome size values exhibited an increasing trend with measured guard cell length, however, no significant correlation was detected (*P* > 0.1; not significant; Fig. 5b); 3) the correlation between ploidy level and number of homeologous copies was significantly correlated (*P* < 0.001; PGLS *R*^2^ = 0.69; LM *R*^2^ = 0.75).

**Fig. 5.**
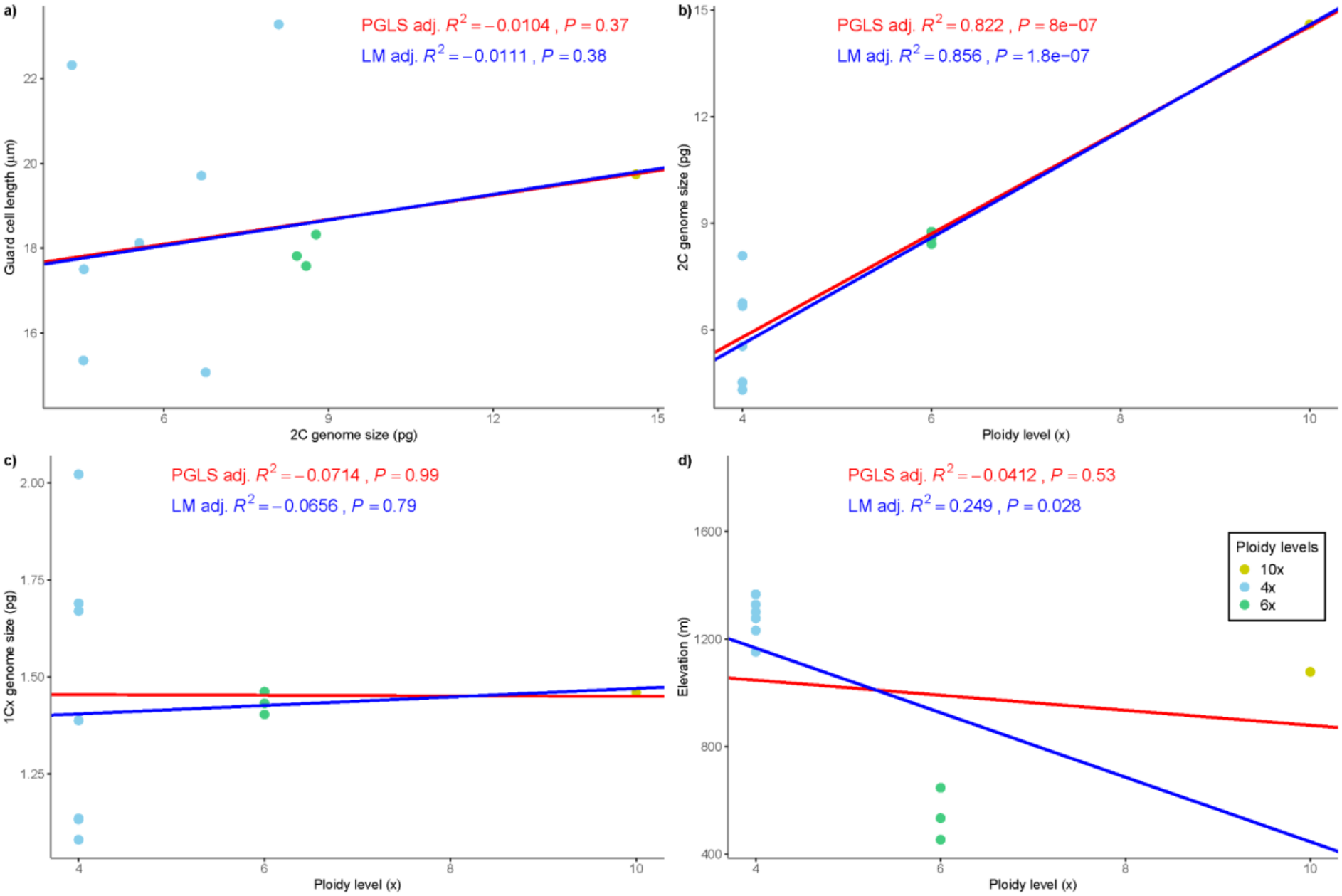
Correlation tests of polyploidy-associated traits by linear model (LM; blue) and phylogenetic generalized least-squares (PGLS; red) regressions. The *R*^2^ and *P* values of each model are shown. a) Correlation between 2C genome size (pg) and stomatal guard cell length (μm). Correlations between ploidy level (*x*) and b) 2C genome sizes (pg), c) 1Cx genome size (pg), and d) elevation (m), respectively.

Among post-WGD divergence associated traits, New Zealand *Azorella* ploidy levels showed no correlation with 1Cx genome size (*P* > 0.1; Fig. 5c), nor with elevation (*P* > 0.1 in the PGLS model; Fig. 5d) or niche breadth (*P* > 0.1; Table 4). Only five bioclimate variables (BIO1 = Annual Mean Temperature, BIO5 = Max Temperature of Warmest Month, BIO6 = Min Temperature of Coldest Month, BIO10 = Mean Temperature of Warmest Quarter, and BIO11 = Mean Temperature of Coldest Quarter) were significantly correlated with higher ploidy levels in the results using LM models (Table 4).

**Table 4.** Correlations tested using a linear model (LM) and phylogenetic generalized least-squares (PGLS) model between ploidy level and 19 different bioclimate layers (for all species of New Zealand *Azorella*) and also niche breadth (for taxa in *Azorella* section *Schizeilema* only). The calculated slope, *R*^2^ and *P* value of each test are shown. *P* value significance levels are represented by asterisks, i.e. * *P* < 0.01; ** *P* < 0.001.

|  | **Slope (LM)** | ***R2 (LM)*** | ***P (LM)*** | **Slope (PGLS)** | ***R2 (PGLS)*** | ***P (PGLS)*** |
|---|---|---|---|---|---|---|
| BIO1 = Annual Mean Temperature | 7.32 | 0.389 | 0.00584 ** | 3.79 | 0.121 | 0.102 |
| BIO2 = Mean Diurnal Range (Mean of monthly (max temp - min temp)) | -0.139 | -0.0683 | 0.841 | -0.126 | -0.0686 | 0.85 |
| BIO3 = Isothermality (BIO2/BIO7) (×100) | 0.406 | 0.311 | 0.0145 | 0.294 | 0.163 | 0.068 |
| BIO4 = Temperature Seasonality (standard deviation ×100) | -65.4 | 0.184 | 0.0552 | -33.2 | -0.00406 | 0.349 |
| BIO5 = Max Temperature of Warmest Month | 5.81 | 0.421 | 0.00391 ** | 3.42 | 0.153 | 0.0746 |
| BIO6 = Min Temperature of Coldest Month | 7.86 | 0.374 | 0.00698 ** | 4.31 | 0.125 | 0.0982 |
| BIO7 = Temperature Annual Range (BIO5-BIO6) | -2.04 | 0.056 | 0.191 | -1.92 | 0.0496 | 0.203 |
| BIO8 = Mean Temperature of Wettest Quarter | 4.54 | 0.115 | 0.108 | -0.0967 | -0.0713 | 0.969 |
| BIO9 = Mean Temperature of Driest Quarter | 6.7 | 0.114 | 0.109 | 6.78 | 0.135 | 0.0894 |
| BIO10 = Mean Temperature of Warmest Quarter | 6.57 | 0.401 | 0.00502 ** | 3.46 | 0.131 | 0.0928 |
| BIO11 = Mean Temperature of Coldest Quarter | 8.35 | 0.381 | 0.00643 ** | 4.46 | 0.123 | 0.0998 |
| BIO12 = Annual Precipitation | -87.2 | 0.00166 | 0.329 | -73.1 | -0.0131 | 0.384 |
| BIO13 = Precipitation of Wettest Month | -6.29 | -0.0353 | 0.496 | -4.88 | -0.0469 | 0.576 |
| BIO14 = Precipitation of Driest Month | -3.31 | -0.0367 | 0.505 | -2.62 | -0.0469 | 0.576 |
| BIO15 = Precipitation Seasonality (Coefficient of Variation) | 0.553 | 0.0882 | 0.14 | 0.481 | 0.0392 | 0.225 |
| BIO16 = Precipitation of Wettest Quarter | -17.1 | -0.0398 | 0.524 | -12.9 | -0.0512 | 0.612 |
| BIO17 = Precipitation of Driest Quarter | -19.5 | 0.014 | 0.289 | -16.7 | -0.00039 | 0.336 |
| BIO18 = Precipitation of Warmest Quarter | -20.3 | 0.014 | 0.289 | -17.7 | 0.00223 | 0.327 |
| BIO19 = Precipitation of Coldest Quarter | -10.8 | -0.0583 | 0.683 | -6.07 | -0.0667 | 0.807 |
| Niche breadth | 0.0545 | 0.122 | 0.101 | -0.00125 | -0.0713 | 0.965 |

## 4. Discussion

The combination of the PacBio platform with a Hyb-Seq approach and the Angiosperms353 bait set (Johnson *et al*. 2019) improved the target gene recovery and their homeologous copy extraction by increasing the length of *de novo* assembled contigs and reducing the intron gaps between target-enriched exons. For New Zealand polyploid *Azorella* in sections *Schizeilema* and *Stilbocarpa*, the comparison of polyploidy-associated traits (i.e., holoploid 2C genome size, the number of extracted homeologous copies, and stomatal guard cell length) provided further evidence of species’ polyploid evolutionary histories and post-WGD divergence.

Furthermore, the haploid 1Cx genome size variation and niche space comparison of 11 taxa in *Azorella* section *Schizeilema* showed different post-polyploidization diversification patterns, which were mostly driven by the phylogenetic relationships (i.e., genome content), different genomic modification processes (1Cx downsizing or upsizing), reticulate histories, niche shift patterns, and the age of the polyploid species.

### 4.1 Hyb-Seq for Polyploid Species

Next-gen sequencing of loci captured by the Angiosperms353 bait set using a Hyb-Seq approach (Johnson *et al*. 2019) has been applied to resolve taxonomic relationships in studies ranging from high-level family classification (Baker *et al*. 2022) to low-level population genetic variation (Slimp *et al*. 2021). Using concordance levels of hundreds of captured single-copy nuclear genes, Hyb-Seq can be particularly useful to identify the lineages that are involved in recent polyploidization and reticulation events of polyploid-rich groups (Nauheimer *et al*. 2021; Thomas *et al*. 2021; Tiley *et al*. 2024). However, to fully resolve the origins of polyploids and to understand their reticulate relationships, including additional homeologous gene copies of target-enriched loci is necessary (Gardner *et al*. 2021; Šlenker *et al*. 2021; Nauheimer *et al*. 2021; Schafran *et al*. 2023; Freyman *et al*. 2023; Tiley *et al*. 2024).

Because the Angiosperms353 bait set was based on the exons of reference sequences, using this bait set can only target most of the exons and limited introns from the enriched reads (Johnson *et al*. 2019). Recovery of such discontinuous exons presents bioinformatic challenges for phasing homeologous genes, especially when these have low sequence divergence (between the contributing parental genomes) or there are further reticulations among the lineages (McKain *et al*. 2018; Tiley *et al*. 2024). As a novel approach, we increased the fragment length of genomic libraries for Hyb-Seq and combined this with sequencing on a third-generation PacBio sequencer to increase the probability of intron recovery, as well as homeolog extraction. We overcame the limitation of PacBio genomic libraries, which typically cannot be used for hybridization with Angiosperms353 baits due to the looped structure of their HiFi reads (Wenger *et al*. 2019), and successfully demonstrated the possibility of sequencing and demultiplexing the Illumina genomic library reads from a PacBio sequencer.

Our results showed PacBio long-read Hyb-Seq approach can recover longer supercontigs (Fig. S2) and about twice as many loci without exon stitching by reducing the number of intron gaps between recovered exons (205 vs. 101 per individual, on average; Table S4). In addition, PacBio long-read Hyb-Seq provides a similarly reliable outcome as traditional Illumina short paired-end Hyb-Seq data (Fig. S1). PacBio Hyb-Seq data can capture the conserved genomic regions in a few kbp length for multiple individuals across different taxonomic levels in one sequence pool. However, PacBio Hyb-Seq can be more sensitive to the DNA quality of starting material compared to Illumina Hyb-Seq (Brewer *et al*. 2019). For example, the highly degraded DNA sample of Azranunculus_NYBG2447 showed a significant difference in the number of genes with exons recovered between two sequence platforms, i.e., only 14 on PacBio vs. 204 on Illumina platforms (Table S4).

Although individual gene trees were likely to be affected by incomplete lineage sorting or potential paralogs (Maddison and Knowles 2006), for taxa in section *Schizeilema*, the repeated patterns of different homeologous copies formed divergent genetic groups among reconstructed multi-labelled gene trees, highlighting the complex evolutionary histories of New Zealand *Azorella* (Ning *et al*. 2026). Moreover, by summarizing all multi-labelled gene trees, the reconstructed ASTRAL-PRO tree of the merged dataset (using sequencing reads from both Illumina and PacBio) showed alternative interspecific relationships among taxa in section *Schizeilema* (Fig. 1) compared to ASTRAL trees that had no homeologous genes (Fig. S1). The topological incongruence may indicate the polyploidization and hybridization evolutionary histories of taxa in *Azorella* section *Schizeilema* (Ning *et al*. 2026). Nevertheless, a more efficient network approach that can remove the homologous gene copy from the extracted homeologs, summarize the discordance levels between homeologous genes, and allow for multiple origins of polyploid species, which remain as a bioinformatics challenge, may in future provide further insights into the species relationships (Ning et al. 2024; Hibbins and Hahn 2022; Rothfels 2021).

### 4.2 Variation across ploidy levels in New Zealand Azorella

#### 4.2.1 Genome Size Variation (2C) and Species Relationships

In a previous study, New Zealand *Azorella* sections *Schizeilema* and *Stilbocarpa* were found to be sister to South American sections *Huanaca*, *Ranunculus and Azorella*, but their phylogenetic relationships remain unresolved (Plunkett and Nicolas 2017; Nicolas *et al*. 2025). The strong phylogenetic signal (λ = 1) that was detected in the 2C genome sizes of taxa among *Azorella* sections *Schizeilema*, *Ranunculus* and *Stilbocarpa* shows that total genome size is significantly correlated to phylogenetic divergence (reviewed in Revell *et al*. 2008).

Therefore, the similarities between 2C genome sizes of *Azorella* in New Zealand and South America may provide additional insight into species relationships. In particular, the New Zealand hexaploids (*A. hookeri*, *A. nitens*, *A. cockaynei*, *A. polaris*), as well as *A. lyallii* (ploidy unknown), in sections *Schizeilema* and *Stilbocarpa* (Table 1) have similar genome sizes (c. 8.0 to 8.5 pg) to their South American relatives in sections *Huanaca*, *Ranunculus* and *Azorella* (2C ranging from 8.13 pg in *A. andina* to 8.53 pg in *A. burkartii*) (Ptáček *et al*. 2023). These similar genome sizes suggest that to resolve the origins of section *Schizeilema* in New Zealand, future studies should include taxa from sections *Huanaca* and *Azorella*.

Although the largest genome size of tetraploid *A. roughii* (2C = 8.09 pg) was similar to that of the hexaploids, it is more likely the result of genome expansion (Fig. 2). On the other hand, *A. colensoi* was previously identified as an allodecaploid that originated between maternal hexaploid *A. hookeri* and paternal tetraploid *A. allanii* (Ning *et al*. 2026), the additive holoploid 2C genome size of *A. colensoi* (2C = 14.60 pg) from *A. hookeri* (2C = 8.77 pg) and *A. allanii* (2C = 6.68 pg) may provide additional evidence of its allopolyploid origin.

#### 4.2.2 Allele Variation Among 353 Single Copy Nuclear Genes

Polyploidization and reticulate evolutionary histories can increase genomic complexity, as well as the copy number variation of assembled alleles among targeted single copy nuclear genes (Johnson *et al*. 2016; Nauheimer *et al*. 2021; Karbstein *et al*. 2022). On the other hand, duplicated gene copies (homologs or homeologs) resulting from WGD can have different fates, e.g., gene loss, subfunctionalization or neofunctionalization (reviewed in Prince and

Pickett 2002; Comai 2005; Wendel 2015). For 353 single copy nuclear loci, the number of extracted genes with the allele variation can vary between different plant groups, e.g., ranging from 1 to 41 in eight sunflower (Asteraceae) subfamilies (Siniscalchi *et al*. 2021), c. 42 in *Veronica* (Plantaginaceae) (Thomas *et al*. 2021) and c. 123 in *Pogonolepis* (Asteraceae: Gnaphalieae) (Schmidt-Lebuhn 2022). However, our results show that both DNA quality and downstream bioinformatic settings can affect allele variation detection (Table S4; Table S5), and since these factors varied among different studies, this may have led to the observed targeted genes with allele variation mentioned above.

Nevertheless, the correlation between gene copy number variation and ploidy level of New Zealand *Azorella* suggested the higher polyploids with sufficient recovered supercontigs were expected to contain more homeologs. All hexaploids (*A. hookeri*, *A. nitens*, *A. cockaynei* and *A. polaris*) and the decaploid (*A. colensoi*) showed a large number of genes with homeologous copies, which indicates their subgenome donors may be from more distantly related species (Table 2). By contrast, the high homeologous copy number seen in NZ2 tetraploids (*A. haastii* subsp. *haastii*, *A. haastii* subsp. *cyanopetala*, *A. hydrocotyloides* and *A. pallida*) compared to *A. exigua* (4*x*; NZ2 group) may result from high levels of gene flow between polyploid species (e.g., Schmickl and Yant 2021), which was also evident in their genetic data when analyzed with a network approach (Ning *et al*. 2026).

#### 4.2.3 Cell Size Variation of Polyploids

Stomatal guard cell length is expected to be positively correlated with larger genome size (Beaulieu *et al*. 2008; e.g., Lattier *et al*. 2019). However, stomatal traits are important for plant leaf physiological functions (e.g., water usage efficiency or photosynthetic rates) (Aasamaa *et al*. 2001), and variation (i.e., plasticity changes) of the stomatal size may also be affected by different environmental conditions and species adaptation processes (reviewed in Hetherington and Woodward 2003; Hodgson *et al*. 2010). For naturally diverged polyploid species, guard cell length or physiological and functional traits of stomata may not correlate with their 2C genome size (Knight and Beaulieu 2008; Wong and Murray 2012; Wei *et al*. 2019).

Our results did not show a significant positive correlation between stomatal guard cell length and 2C genome size of taxa in section *Schizeilema* (Fig. 5b), which may be due to species of different ploidy levels occupying different habitats (Fig. 3). The three hexaploids (*A. hookeri*, *A. nitens*, *A. cockaynei*) are found mostly at lower elevations (c. 400 m to 600 m) compared to tetraploids, which are all alpine (c. 1,200 m to 1,500 m) (Fig. 5d). Among the NZ2 tetraploids that have similar genomic content, stomatal guard cell length variation (Fig. S3) may indicate different adaptation processes in the New Zealand mountains in different regions (Fig. 3) (e.g., Joly *et al*. 2014).

### 4.3 Post-WGD Genome Size Variation (1Cx)

Most post-polyploidization diversification is related to the process of diploidization (Simonin and Roddy 2018; Clark and Donoghue 2018; Li *et al*. 2021). Indeed, diploidization or genome downsizing is evident in many polyploid-rich plant lineages (Leitch and Bennett 2004), e.g., *Veronica* (Plantaginaceae) (Meudt *et al*. 2015), *Allium* (Amaryllidaceae) (Wang *et al*. 2021). However, this trend may vary in different plant groups (e.g., 1Cx upsizing or no correlation between ploidy and 1Cx), e.g., *Chenopodium* (Amaranthaceae) (Mandák *et al*. 2016), *Nicotiana* (Solanaceae) (Leitch *et al*. 2008) and *Plantago* (Plantaginaceae) (Wong and Murray 2012).

*Azorella* section *Schizeilema* showed post-polyploidization diversification patterns in 1Cx genome size variation that differed among taxa in three ploidy levels (Fig. 5c). On the one hand, in comparison to the estimated ancestral 1Cx genome size of their South American ancestors, New Zealand polyploid taxa in *Azorella* sections *Schizeilema* (excluding *A. roughii*) and *Stilbocarpa* (only hexaploid *A. polaris* included) showed a downward trend (Fig. 2). However, 1Cx genome sizes within section *Schizeilema* showed no negative correlation with ploidy level (Fig. 5c). This pattern could be explained by the multiple origins (i.e., different subgenome donors) of tetraploids and hexaploids in section *Schizeilema* (Ning *et al*. 2026). The additional combination of dissimilar genomes via allopolyploidization or hybridization may buffer the downsizing trend or even increase the 1Cx value in polyploids. Furthermore, the decaploid *A. colensoi* has a similar 1Cx as the hexaploids (Fig. 2), which may be due in part to the young age of *A. colensoi* (less than 50,000 years ago) (Ning *et al*. 2026). Indeed, Leitch et al. (2008) showed the diploidization process may relate to the divergence time of the allotetraploids in *Nicotiana*. Weiss-Schneeweiss et al. (2006) also indicated the neopolyploids in *Orobanche* may need longer evolutionary time to show genomic reduction. By contrast, the NZ2 tetraploids (*A. haastii* subsp*. haastii*, *A. haastii* subsp*. cyanopetala*, *A. hydrocotyloides* and *A. pallida*) exhibited clear genomic downsizing in section *Schizeilema* (Fig. 2). Such a trend may result from adaptive evolution of divergent habitat conditions (Fig. 3) (e.g., Moraes *et al*. 2022; Luque *et al*. 2022).

Although the evolutionary history of genome size may vary in different lineages, the diploidization process is nevertheless an important process for the long-term survival of polyploid species (Petrov 2002; Wang *et al*. 2021; Faizullah *et al*. 2021). This is because the accumulated larger genome sizes in polyploids will have higher nutrition requirements (e.g., N and P) to maintain the integrity of the duplicated genome (e.g., for DNA repair) (Novák *et al*. 2020), which may limit nutrition to support cellular activities (e.g., photosynthesis and growth) (Kang *et al*. 2015; Faizullah *et al*. 2021). In addition, polyploids may benefit from WGD in the short-term via selective advantages by masking the expression of recessive deleterious mutations due to gene redundancy (Comai 2005; Conover and Wendel 2022).

However, genome upsizing can increase the accumulation of deleterious mutations and eventually have a negative impact on the fitness of polyploids (Otto and Whitton 2000; Arrigo and Barker 2012). In the future, with the improvements of inferring polyploid species phylogenetic relationships using the advanced sequencing platforms, the post-polyploidization genomic evolution in polyploids may begin to show a more detailed pattern (Rothfels 2021; Wang *et al*. 2021).

### 4.4 Post-WGD Niche Evolution

Niche shifting after WGD is shown to be an important factor that can promote the divergence of polyploids from their diploid progenitors (Marchant *et al*. 2016), as well as the divergence between closely related polyploids (Joly *et al*. 2014; Padilla-García *et al*. 2023). On the one hand, environmental conditions had no clear pattern with the ploidy level changes in section *Schizeilema* (Table 4). By contrast, using niche overlap and niche breadth (e.g., Marchant *et al*. 2016), different niche evolution patterns (i.e., niche contraction, niche novelty, and niche conservatism) have been observed in *Azorella* section *Schizeilema* taxa with different ploidy levels.

The similar 1Cx values of the three closely related hexaploids (*A. nitens*, *A. hookeri* and *A. cockaynei*) indicated similar post-polyploidization genomic modification processes for these taxa (Fig. 2). Highly overlapped niche space and similar niche characterization (i.e., niche breadth) between *A. nitens* and *A. hookeri* suggested niche conservatism (Table 3; Fig. 4). The niche space of *A. cockaynei* was also highly overlapped with *A. nitens* and *A. hookeri*, but by contrast, its smaller niche breadth may indicate niche contraction (Table 3). Allo-decaploid *A. colensoi* showed highly overlapped niche space with one of its parental species, *A. allanii*.

However, it has a smaller niche breadth compared to its parental species, *A. hookeri* and *A. allanii* (Table 3), which may indicate the niche contraction or the young age of this neopolyploid (Ning et al. 2026), i.e., it may be too early in the evolutionary history of this species to detect its evolutionary change.

The tetraploids (*A. allanii* and *A. roughii*) in the NZ1 group and *A. exigua* in NZ2 had higher 1Cx genome size compared to the remaining NZ2 tetraploids (*A. haastii* subsp*. haastii*, *A. haastii* subsp*. cyanopetala*, *A. hydrocotyloides* and *A. pallida*) (Ning *et al*. 2026). The divergence between sister species *A. allanii* and *A. roughii* was most likely due to different post-WGD genomic modification processes (i.e., 1Cx expansion in *A. roughii*) (Fig. 2) (e.g., Kang *et al*. 2014; Qiu *et al*. 2019), as well as niche divergence that showed intermediate niche overlap (Schoener’s *D* = 0.56) and smaller niche breadth in *A. roughii* (Table 3; Fig. 4).

Although *A. exigua* has a similar 1Cx value to *A. allanii*, it showed overall the lowest niche overlap among all species pairs (average Schoener’s *D* = 0.39) (Fig. 4) and the smallest niche breadth, which may suggest it has a novel niche compared to all other tetraploids in this group. Indeed, *A. exigua* also showed diverged leaf morphology and different populations were always monophyletic in the phylogenetic trees using different genetic markers (i.e., single copy nuclear genes, nrDNA, and plastome; (Ning *et al*. 2026)). Hence, *A. exigua* emerged as a distinct lineage compared to all other NZ *Azorella* taxa. By contrast, the other NZ2 tetraploids showed high niche overlap (average Schoener’s *D* = 0.69) and similar niche breadth values, which suggest niche conservatism. Compared to the radiation of monophyletic tetraploids in the New Zealand South Island endemic genus *Pachycladon* (Brassicaceae) (Joly *et al*. 2014), which showed limited gene flow and clear niche shift signals among species, the niche conservatism of NZ2 *Azorella* tetraploids may instead point to interspecific gene flow.

## 5. Conclusion

Polyploidization and hybridization events contributed to the origin of several lineages in *Azorella* section *Schizeilema*. Each lineage showed unique post-polyploidization diversification patterns. Our results highlighted the importance of comparing polyploidy-associated traits and niche spaces among polyploid species to understand their macroevolutionary divergence patterns. In addition, compared to a diploid-tetraploid plant system, this insular polyploid-rich genus proved to be a more complex evolutionary model for exploring the consequences of WGD on a macroevolutionary scale. For example, including events such as gene flow between polyploids, additional mixing of dissimilar genomes via allopolyploidization or hybridization, and species diversification related to geological events or habitat differences. Moreover, the increasing ability to recover homeologous sequences via third-generation platforms for phylogenetic inference of polyploid species can provide further insights into their species relationships and diversification patterns.

## 6. Supplementary Appendix

**Appendix S1** Modified genomic library construction steps

The NEBNext^®^ UltraTM II Library Prep kit protocol comprises four main steps, i.e. 1) DNA fragmentation, 2) adaptor ligation, 3) size selection, and 4) barcoding via PCR amplification. However, the standard NEB protocol can yield a maximum genomic library size of 1 kbp, because the binding buffer of the AMPure XP Beads (Beckman Coulter) used in the size selection step can only select fragments from 150 to 800 bp. Therefore, we followed the instructions in Stortchevoi et al. (2020), changing the concentration of NaCl in the binding buffer to increase the molecular weight capacity and to capture larger DNA fragments. The new buffer is made up of 20% PEG 8000 + 0.7 M NaCl + 10 mM Tris–HCl + 1 mM EDTA + 0.05% Tween 20, pH 8.0 @ 25 °C.

We started with c. 300 ng input DNA with a high molecular weight band and reduced the fragmentation from 10 min to 2-3 min to increase the portion of larger DNA fragments retained. After the standard adaptor ligation steps, a 1x ratio AMPure XP Beads in the original binding buffer was added to perform a size selection and pull out fragments larger than 200 bp. The supernatant was incubated for 5 min, and all the liquids were removed using a pipettor, such that only the pellet beads bound with selected DNA fragments were left on the magnetic rack. The beads were washed twice using 200 μl freshly prepared 80% ethanol, and air dried for 3 min at room temperature.

The pelleted beads were resuspended in 35 μl 1x TE buffer to release the bound DNA fragments. Next, a 0.75x ratio of new binding buffer was added and pipetted up and down 10 times to allow the desired DNA fragments to reattach to the beads. After 10 min incubation, the undesired DNA fragments (< 500 bp) in the supernatant were removed, and the pellet beads were washed twice using 200 μl freshly prepared 80% ethanol. Then the beads were eluted in 0.1x TE up to a total volume of 10 ul to continue the standard NEB protocol, including barcoding via PCR amplification.

**Appendix S2.** LIMA parameter settings

1. PacBio-sequenced Illumina genomic library reads are expected to be in the following structure: [Illumina adaptor] + [Barcode1] + [NEB adaptor] + [Insertion between 500 bp ∼ 2 kbp] + [NEB adaptor] + [Barcode2] + [Illumina adaptor]
2. We first generated a barcode fasta file (i.e., PacBio_barcode.lima.fasta) that included the sample names and the barcode pair as below: > Sample1.1 [Illumina adaptor] + [Barcode1] + [NEB adaptor] > Sample1.2 [Illumina adaptor] + [Barcode2] + [NEB adaptor]
3. Then we used the following command to demultiplex the PacBio reads from the compressed Lib22_HiFi.fastq file: ./lima --peek-guess --hifi-preset ASYMMETRIC --store-unbarcoded Lib22_HiFi.fastq \ PacBio_barcode.lima.fasta output_lima.fastq --split-named

**Appendix S3.** Phylogenetic reconstruction of PacBio- and Illumina-sequenced datasets

The supercontigs of each individual’s targeted single copy nuclear genes were extracted using HybPiper v2 (Johnson *et al*. 2016). The target enrichment mega fasta reference file from McLay et al. (2021) was selected as a reference. For the *de novo* assembling steps, BWA (Li 2013) was selected for reads mapping to the reference files for both PacBio and Illumina datasets. The intron and supercontig extractions were completed using the command ‘--run_intronerate’. In addition, for the Illumina dataset, we used the option ‘--merged’ to allow paired-end reads to be merged when extracting exons in SPAde (Bankevich *et al*. 2012). In contrast, PacBio reads were treated as single-end reads in HybPiper.

Extracted supercontigs for both datasets were initially analysed separately to compare the topologies of the resulting phylogenetic tree. Specifically, the supercontigs were aligned using MAFFT v.7.429 (Katoh and Standley 2013) with ‘--auto’ option, then trimmed in trimAl v.1.4 (Capella-Gutiérrez *et al*. 2009) to remove gap sites present in 30% or more of the sequences (-gt 0.7). Individual gene trees were reconstructed using IQ-TREE2 v. 2.2.0.5 (Minh *et al*. 2020) with automatic model selection using ModelFinder (Kalyaanamoorthy *et al*. 2017), and a bootstrapping analysis was run on each gene tree 1000 times (-B 1000). All the nodes with bootstrapping values less than 30% in each gene tree were collapsed using the commands ’i & b<=30’ in ‘nw_ed’ (https://github.com/tjunier/newick_utils) (Junier and Zdobnov 2010).

Node-collapsed gene trees were rooted to the selected outgroup *A. lycopodioides* using ‘reroot_trees.py’ (https://github.com/mossmatters/phyloscripts/tree/master/phypartspiecharts). Next, gene trees that contained the outgroup were selected and summarized into ASTRAL trees using ASTRAL v.5.7.7 (Mirarab *et al*. 2014) for the PacBio dataset and Illumina datasets, respectively. The concordance levels among selected genes were calculated in PhyParts (https://bitbucket.org/blackrim/phyparts) (Smith *et al*. 2015) and ‘phypartspiecharts.py’ (https://github.com/mossmatters/phyloscripts/tree/master/phypartspiecharts). We plotted the concordance levels of gene trees using pie chart using the ggtree package (Yu *et al*. 2017) in R v.4.0.1 (R Core Team 2014) (Fig. S1). In addition, we combined the supercontigs extracted from both Illumina and PacBio datasets for each gene. Using similar steps and thresholds as above, we reconstructed the phylogeny that included individuals that had been sequenced on both platforms (Fig. S2).

**Appendix S4.** Phylogenetic reconstruction of New Zealand *Azorella* individuals using merged data from both the Illumina and PacBio datasets PacBio and Illumina sequence reads were merged with the following settings to improve the extraction of HybPiper supercontigs: the merged Illumina paired-end reads using PEAR v.0.9.11 (Zhang *et al*. 2014) were added to the PacBio reads. Two individuals (i.e., Azlycopodioides_NYBG2433_illumina and Azranunculus_NYBG2447_merged) were excluded from the next filtering step due to large missing data or only Illumina Hyb-Seq data was available.

We selected 227 genes without stitched exons and each gene has at least four taxa with extracted supercontigs, a minimal requirement for reconstructing a gene tree with bootstrap value, using the HybPiper output of the gene recovery rates for only 19 individuals (Table S5). Using ‘paralog_retriever’ in HybPiper with the default settings, the supercontigs and their extracted homeologs of 227 gene trees (i.e., multi-labelled gene trees) were reconstructed in IQ-TREE2 v. 2.2.0.5 (Minh *et al*. 2020) and summarised into a species tree in ASTRAL-PRO (Zhang and Mirarab 2022) (for details see Methods).

Furthermore, we calculated the average number of homeologous copies per targeted locus for 19 individuals, to test if higher-level (i.e., 6*x*, 10*x*) polyploids would have more homeologs per targeted locus. In addition, to reduce the effects of missing data, we selected 189 genes out of 227 genes using the following thresholds: 1) each gene had all 19 individuals present (i.e., individual number ≥ 19); 2) there was at least one gene with allele variation detected (i.e., mean homeologous copy number per gene > 1); 3) a gene can only have a maximum of 5 homeologous copies (i.e., only two loci had values higher than 5 and may contain assembly errors). Therefore, 189 genes without stitched exons and with an average number of extracted homeologs between 1 to 5 per targeted locus were selected.

The average supercontig recovery rates (i.e., the length of recovered supercontigs / reference exon length) for the same selected 189 genes were calculated to rule out the possibility that insufficient sequence reads were the cause of a low number of homeolog copies being extracted (Table 2).

## 7. Supplementary Figures

**Figure S1.** ASTRAL topologies and gene concordance level comparison of phylogenetic trees of New Zealand *Azorella* based on a) Illumina and b) PacBio datasets. The colour of the text of the sampled individual names represents their phylogenetic groups in Fig. 1. Each node is labelled with a local posterior probability in red (0 to 1), two numbers in black (the number of gene trees that are concordant with that node/the number of gene trees that are discordant), and a pie chart showing the concordance level (blue = concordant, green = discordant with a main alternative, pink = discordant with all remaining alternatives, and grey = uninformative).

**Figure S2.** ASTRAL phylogenetic tree of combined data for 21 individuals of New Zealand and Australian *Azorella* and supercontig recovery rate heatmap (ranging from 0 to 500%, 100% = fully recovered genes of the reference exon length). For information about the numbers and pie charts at the tree nodes, and the heatmap, see Fig. S1.

**Figure S3.** Measured stomatal guard cell length for 18 *Azorella* taxa. Each dot represents one measured guard cell in the upper plot, and each dot represents one individual in the lower plot. Taxa are coloured by their ploidy levels.

**Figure S4.** Correlation plot between 19 bioclimate environmental layers (bio1 to bio19) and the elevation layer (alt) that were used for ecological niche modelling of mainland New Zealand species of *Azorella*. The size of the circle indicates correlation level, with larger circles representing higher correlation levels between two environmental layers.

## 8. Supplementary Tables

**Table S1.** Names of species, subspecies and sections of *Azorella* individuals sampled for phylogenetic tree reconstruction (Plunkett and Nicolas, 2017). Ploidy levels were inferred from previously published chromosome numbers (Moore 1967; Hair 1980; Beuzenberg and Hair 1983). Species are ordered first by section and then by ploidy levels.

**Table S2.** The Illumina ID and PacBio ID of sequenced individuals of New Zealand *Azorella* for phylogenetic tree reconstruction. Voucher specimens are lodged at the following herbaria: CHR, WELT, MPN, and NYBG.

**Table S3.** Total number of reads and the read lengths (in bp) of PacBio sequenced individuals of New Zealand *Azorella*. Individuals are sorted in alphabetical order.

**Table S4.** HybPiper2 output for Illumina- and PacBio-sequenced individuals of *Azorella* (see column, Group). The percentage of on-target reads (PctOnTarget) shows the proportion of mapped reads (ReadsMapped) among the total number of reads (NumReads). Genes with exon contigs extracted (GenesWithSeq), extracted genes with flanking regions (GenesAt150pct), and two categories of paralog detection by length (ParalogWarningsLong) and depth (ParalogWarningsDepth), were calculated for each individual. The genes without (GenesWithoutStitchedContigs) or with (GenesWithStitchedContigs) stitched exons are also shown. Individuals are sorted in alphabetical order.

**Table S5.** HybPiper2 output for the Illumina and PacBio merged dataset of New Zealand species of *Azorella*. See Table S4 for additional information. Individuals are sorted in alphabetical order.

**Table S6.** Measured genome sizes of 13 *Azorella* taxa from 28 individuals. For information about genetic groups and ploidy level see Table S1 and Fig.1. Species within each genetic group are in alphabetical order, and by increasing 2C values within each taxon.

**Table S7.** The measured stomatal guard cell length differences (μm) between different samples (silica gel-dried vs. herbarium specimen) in five tested individuals of New Zealand *Azorella* species.

**Table S8.** The measured guard cell length (μm) for each *Azorella* taxon. Species names, herbarium voucher, their number of replicates measured and sample source (silica gel-dried vs. herbarium specimen) are included. Species are sorted in alphabetical order, and each taxon is ordered by the measured guard cell length.

**Table S9.** The important environmental predictors in ecological niche modelling using ENMTools for species of mainland New Zealand *Azorella*. Darker colours represent more important predictors.

## Data Availability

The PacBio Hyb-Seq reads are available at NCBI BioProject ID: PRJNA911442. The scripts for conducting the analyses are available at: https://github.com/WeixuanPlant/PostWGD_Azorella

## Authorship Contribution

**Weixuan Ning** - Conceptualization, Writing - original draft, Methodology, Formal Analysis, Data curation. **Heidi Meudt** - Conceptualization, Funding acquisition, Methodology, Data curation, Project administration, Supervision, Writing - review and editing. **Peter Heenan** - Data curation, Writing - review and editing. **William Lee** - Conceptualization, Funding acquisition, Writing - review and editing. **Jennifer Tate** - Conceptualization, Funding acquisition, Methodology, Data curation, Project administration, Supervision, Writing - review and editing.

## Acknowledgements

We thank Caroline Mitchell, who helped W.N. with the flow cytometry protocol to estimate genome size of *Azorella* at Manaaki Whenua - Landcare Research, Lincoln. A very special thanks to Xiaoxiao Lin at Massey Genome Service, who made an enormous effort to polish the laboratory steps for PacBio sequencing with W.N. We are grateful to all staff from Massey University Manawatū Microscopy and Imaging Centre for assisting W.N. with stomatal guard cell length measurement using SEM. Thanks to the New Zealand eScience Infrastructure (NeSI) for providing high throughput computing resources.

