## Supplemental figures for "Macroevolutionary diversification patterns of the polyploid-rich genus *Azorella* (Apiaceae) in New Zealand"

### Supplementary Figures

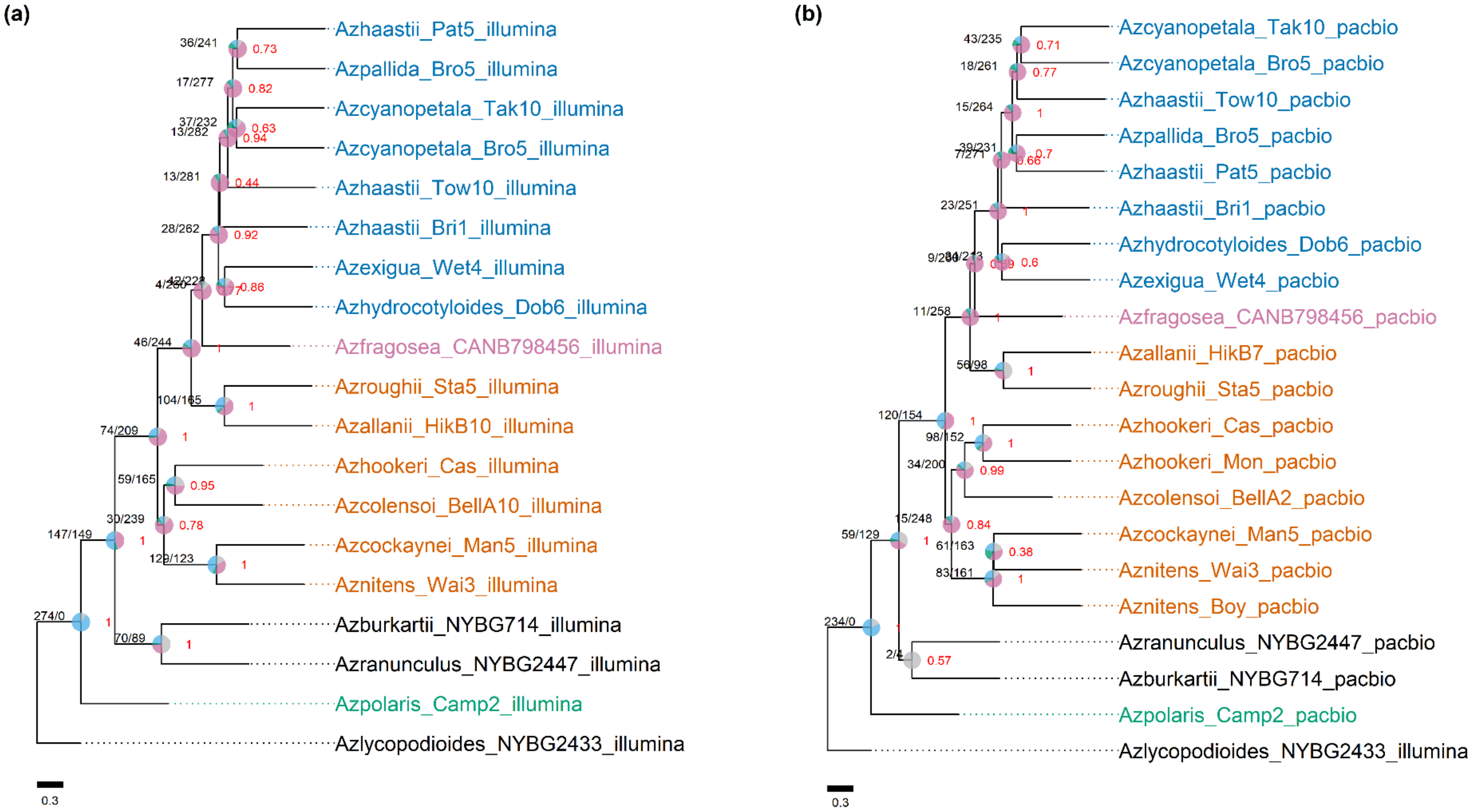


**Figure S1.** ASTRAL topologies and gene concordance level comparison of phylogenetic trees of New Zealand *Azorella* based on a) Illumina and b) PacBio datasets. The colour of the text of the sampled individual names represents their phylogenetic groups in Fig. 1. Each node is labelled with a local posterior probability in red (0 to 1), two numbers in black (the number of gene trees that are concordant with that node/the number of gene trees that are discordant), and a pie chart showing the concordance level (blue = concordant, green = discordant with a main alternative, pink = discordant with all remaining alternatives, and grey = uninformative).

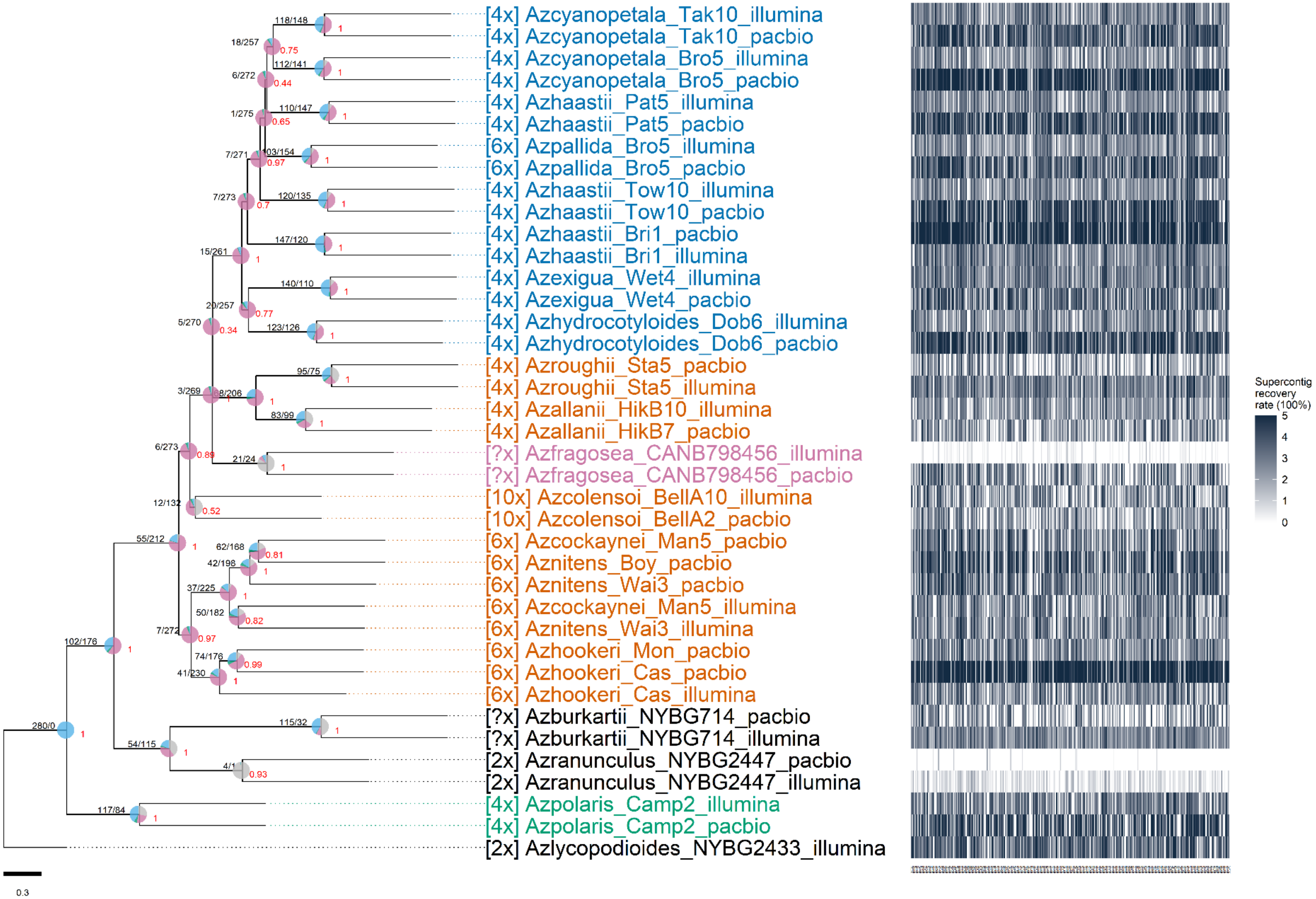


**Figure S2.** ASTRAL phylogenetic tree of combined data for 21 individuals of New Zealand and Australian *Azorella* and supercontig recovery rate heatmap (ranging from 0 to 500%, 100% = fully recovered genes of the reference exon length). For information about the numbers and pie charts at the tree nodes, and the heatmap, see Fig. S1.

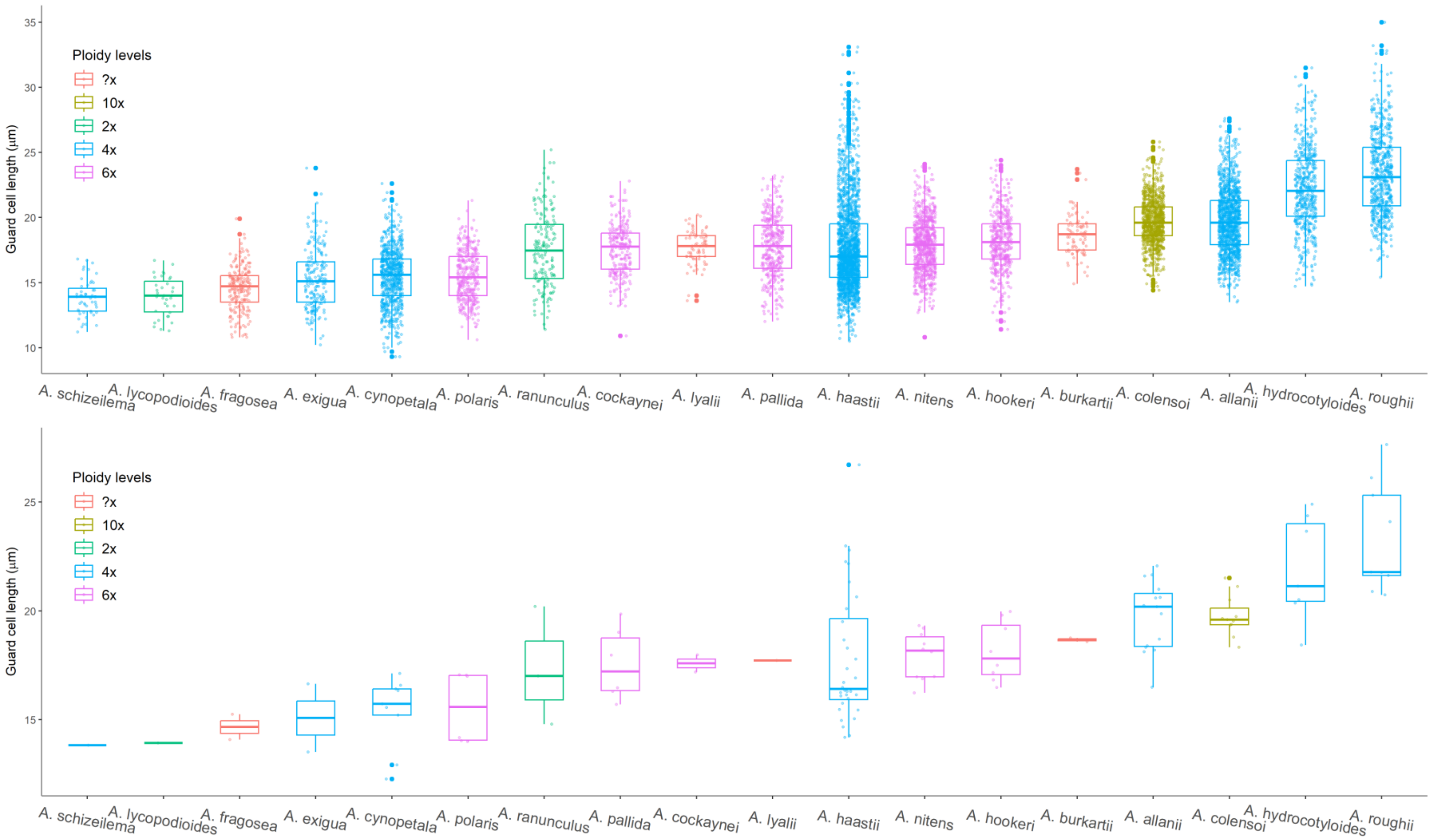


**Figure S3.** Measured stomatal guard cell length for 18 *Azorella* taxa. Each dot represents one measured guard cell in the upper violin plot, and each dot represents one individual in the lower box plot. Taxa are coloured by their ploidy levels.

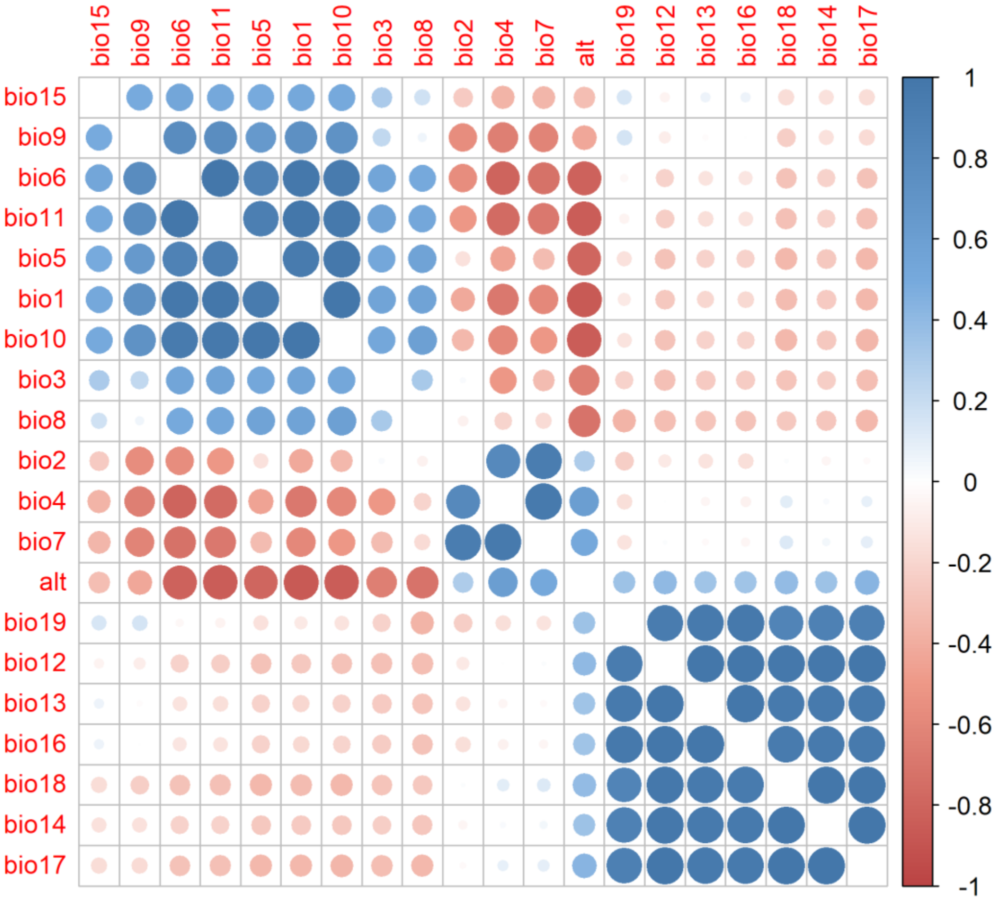


**Figure S4.** Correlation plot between 19 bioclimate environmental layers (bio1 to bio19) and the elevation layer (alt) that were used for ecological niche modelling of mainland New Zealand species of *Azorella*. The size of the circle indicates correlation level, with larger circles representing higher correlation levels between two environmental layers.
